# Homeostatic regulation and physiological costs of microplastics in the giant unicellular filter feeder *Stentor roeselii*

**DOI:** 10.64898/2026.12.18.772792

**Authors:** Yan Zhao

## Abstract

Dynamic endomembrane remodelling sustains cellular compartmentalisation and homeostasis. Filter-feeding ciliates coordinate ingestion, digestion and egestion within a single cell, transferring matter and energy through aquatic microbial food webs. How repeated ingestion and egestion of microplastics affect membrane turnover and cellular homeostasis remains unclear. We established clonal cultures of the giant ciliate *Stentor roeselii* and combined live-cell imaging, feeding assays, transcriptomics and biochemical measurements to assess responses to 1 μm polystyrene microplastics. Particles ingested with *Chlamydomonas reinhardtii* aggregated in food vacuoles and were egested primarily through the cytoproct. Exposed cells formed a transparent adhesive sheath rarely seen in routine cultures. Cortical granules became sparser and less regularly arranged. Net population growth declined and feeding recovery lagged after external particles were removed. We identified 377 differentially expressed genes. At 12 h, *Syntaxin-like* and *Acyl_transf_3* were downregulated, whereas *Patatin-like* and *Tubulin-like* were upregulated. *Actin-like* and the mitochondrial carrier candidate *Mito_carr* were downregulated at both 12 and 24 h. Chaperone, ubiquitin system and mitochondrial protease genes responded predominantly at 12 h, alongside respiratory chain genes. At 24 h, fewer genes responded and cyclin expression diverged. Upregulated genes were enriched for glutathione metabolism at both times, with multiple GST and AKR genes induced. By 24 h, catalase and glutathione peroxidase activities approached control levels, yet malondialdehyde exceeded control levels, suggesting increased lipid peroxidation. These findings link structural renewal to transcriptional responses involving membrane trafficking, proteostasis and redox regulation and reveal physiological costs that outlast exposure.

## Introduction

By grazing on bacteria and microalgae, ciliates transfer microbial production to higher trophic levels. They thus link the microbial loop to classical aquatic food webs and contribute to the transformation of organic matter and the transfer of energy (Sherr and Sherr, 1987; Dolan, 1991; Calbet and Saiz, 2005). This trophic role depends on the close coordination of food capture, intracellular digestion and egestion (Fenchel, 1980; Allen and Fok, 2000). Continuous filter feeding also exposes ciliates to suspended particles of little nutritional value. Microplastics, widespread contaminants of fresh waters (Baldwin et al., 2016), can enter food vacuoles alongside natural food (Bermúdez et al., 2021; Nałęcz-Jawecki et al., 2021). Although several ciliates aggregate and egest ingested microplastics (Bermúdez et al., 2021; Perkins et al., 2025), exposure can impair feeding, growth and population performance. Polystyrene microplastics reduce cell size, abundance and biomass in *Uronema marinum* (Zhang et al., 2021b) and, at high concentrations, reduce ingestion and growth rates in *Euplotes vannus* (Zhou et al., 2024). Microplastic ingestion also suppresses population growth in *Tetrahymena pyriformis* (Perkins et al., 2025). In *Stentor coeruleus*, exposure causes the blue colour of the cell to fade and reduces feeding. Both effects are reversible after microplastic removal, but feeding recovers later than pigmentation (Wang et al., 2026). Thus, the physiological effects of microplastics on unicellular filter feeders can persist after external exposure ends. How repeated ingestion and egestion of these particles affect the maintenance of cellular structure and function, and which molecular responses underlie these effects, remain unclear.

Ciliates coordinate feeding, digestion, egestion, secretion, defence and osmoregulation within a single, highly compartmentalised cell. These processes depend on dynamic interactions between the endomembrane system and the cytoskeleton (Lynn, 2008; Guerrier et al., 2017; Plattner, 2022). Vesicular transport redistributes cargo and recycles membrane components between compartments, whereas selective fusion with target membranes helps preserve the distinctive composition and function of each compartment (Bonifacino and Glick, 2004). In *Paramecium*, studies of syntaxin localisation and of the membrane fusion regulator N-ethylmaleimide-sensitive factor (NSF) have revealed how membrane trafficking supports feeding and other cellular functions (Kissmehl et al., 2002, 2007). Discoidal vesicles travel along microtubular ribbons and fuse with the cytopharyngeal membrane to supply membrane for expanding food vacuoles (Allen, 1974; Schroeder et al., 1990). As food vacuoles mature, they acidify and fuse with lysosomes. Undigested material is eventually egested through the cytoproct, and some vacuolar membrane is retrieved and reused in new food vacuoles (Allen and Fok, 1980; Fok et al., 1987; Allen and Fok, 2000). Studies in *Tetrahymena thermophila* further illustrate the contribution of the cytoskeleton to this cycle. Actin participates in phagocytosis, food vacuole formation and membrane retrieval at the cytoproct, whereas microtubules may transport the resulting vesicles (Williams et al., 2006; Sugita et al., 2009). Lipid composition also influences vesicle budding and fusion through its effects on bilayer fluidity and curvature (Bonifacino and Glick, 2004). For example, *Tetrahymena* maintains membrane fluidity during thermal acclimation by altering its membrane lipid composition (Nozawa, 2011). Sustained feeding therefore requires membrane trafficking, cytoskeletal dynamics and lipid remodelling to support the continuous recycling and renewal of food vacuole membranes. Repeated ingestion and egestion of microplastics may alter the demand for membrane supply, retrieval and renewal, with consequences for other membrane-dependent functions and for cellular homeostasis.

In addition to occupying space within the cell and potentially increasing the demand for membrane turnover, microplastics can be chemically active. Hydroxyl radicals (•OH) can form spontaneously at the interface between certain hydrophobic microplastics and water, accompanied by biomolecular adsorption, protein aggregation and oxidative damage (Qian et al., 2026). Studies in ciliates and metazoans have implicated conserved processes including glutathione (GSH) metabolism, chaperone-assisted protein folding and ubiquitin-dependent protein quality control in the response to microplastic exposure (Paul-Pont et al., 2016; Kaloyianni et al., 2021; Soares et al., 2023; Wang et al., 2026). Mechanistic studies across eukaryotes link redox regulation to proteostasis, cytoskeletal dynamics and membrane trafficking. In yeast, reversible S-glutathionylation of the endoplasmic reticulum chaperone BiP enhances its ability to suppress protein aggregation (Wang and Sevier, 2016). In mammalian neutrophils, S-glutathionylation of actin regulates filament assembly and phagocytosis (Sakai et al., 2012). Oxidative modification of tubulin affects microtubule stability in cardiomyocytes, whereas oxidation of NSF inhibits vesicular exocytosis in endothelial cells (Matsushita et al., 2005; Goldblum et al., 2021). The redox sensitivity of cytoskeletal and membrane fusion proteins suggests that microplastic-induced oxidative stress could further disrupt membrane turnover and the physiological processes it supports.

The core machinery for membrane transport and fusion is highly conserved across eukaryotes (Kloepper et al., 2007; Dacks and Field, 2018). Studies of mammalian intestinal epithelial cells, macrophages and neuronal cells have linked the intracellular processing of microplastics and nanoplastics to endomembrane trafficking and documented effects on intracellular digestion and vesicular exocytosis (Liu et al., 2025; Codo et al., 2026; Wei et al., 2023). These studies have focused on specialised functions of individual cell types. Less is known about how sustained particle processing affects coordination among subcellular compartments and, in turn, whole-cell homeostasis. Free-living ciliates integrate nutrient acquisition, intracellular transport, secretion, structural renewal and reproduction within one cell, allowing changes in subcellular organisation to be examined in relation to the performance of the entire organism. The large size, ordered cortex and structural plasticity of ciliates of the genus *Stentor* have long made them valuable models for morphogenesis and regeneration (Tartar, 1961; Slabodnick et al., 2014; Zhang et al., 2021a; Sood et al., 2022). How they renew subcellular structures while maintaining physiological function during sustained environmental stress is less well understood. *Stentor roeselii* feeds primarily on small particles (Kim et al., 2007). Its prominent oral apparatus and readily visible food vacuoles allow ingestion, intracellular transport and egestion to be followed in living cells. Regularly arranged cortical granules and the mucous lorica secreted by attached cells provide morphological landmarks for examining changes beyond the digestive compartments (Tartar, 1961; Küppers and Claps, 2016). The recently characterised genome of *S. roeselii* provides a resource for investigating the molecular basis of these structural and physiological changes (Zheng et al., 2025).

We established a clonal culture and microplastic exposure system for *S. roeselii* to examine how a highly compartmentalised unicellular organism maintains its structure and function while repeatedly ingesting and egesting persistent particles. Using 1 μm polystyrene microplastics, we combined live-cell imaging with transcriptomic analysis to relate particle processing and changes in cortical granule arrangement and surface coverings to the timing of transcriptional responses associated with membrane trafficking, cytoskeletal remodelling and lipid metabolism. We examined how these responses related to redox regulation, protein quality control and energy metabolism. To assess their physiological significance, we measured biochemical indicators of redox status, net population growth during exposure and feeding recovery after external particle removal. Our aim was to identify the physiological costs and molecular correlates of sustained particle processing in a unicellular filter feeder, providing a comparative perspective on endomembrane dynamics and homeostasis in eukaryotes and their potential implications for the transfer of matter and energy through aquatic microbial food webs.

## Materials and methods

### Clonal culture, microplastic exposure and feeding recovery

We established clonal cultures of *Stentor roeselii* in sterilised mineral water and fed them *Chlamydomonas reinhardtii* every 3 days, following the feeding schedule used for *S. coeruleus* (Wang et al., 2026). We randomly allocated cells to wells of 12-well plates at an initial density of 10 cells ml^−1^. We exposed cells to polystyrene microplastics (PS-MPs, nominal diameter 1 μm) at 0, 10, 20, 30, 40, 60, 80 or 100 mg/L, with three replicates per concentration. We counted live cells every 24 h for 72 h and expressed relative live cell abundance as a percentage of the initial count (means±s.e.m.). Based on changes in relative abundance and cell morphology, we selected 30 mg/L for subsequent experiments.

We used bright-field and fluorescence microscopy (BX53, Olympus) to follow the ingestion of microplastics and algae, the movement of food vacuoles and the egestion of their contents. We recorded the formation of surface coverings and particle adhesion and compared cortical granule arrangements in exposed and control cells. These observations were qualitative. We did not quantify intracellular particle loads or egestion rates.

In a separate feeding recovery experiment, we washed cells three times in sterilised mineral water after 24 h of exposure to 30 mg/L PS-MPs. We adjusted both previously exposed cells and unexposed controls to 10 cells ml^−1^ and provided fresh *C. reinhardtii*. Taking removal of external microplastics as time zero, we measured algal abundance at 6, 12, 24, 48, 72 and 96 h. We added algae again at 120 h and repeated measurements at 144, 168, 192 and 216 h. We estimated mean algal intake per ciliate (10^2^ algal cells per individual) from changes in algal abundance and compared the groups at each time point. We used four replicates per treatment and report means±s.d. at each time point.

### RNA sequencing, transcript quantification and differential expression

We sampled a common untreated control group and two groups exposed to 30 mg/L PS-MPs for 12 or 24 h. Each group comprised three biological replicates of 1000 cells each (Table S1). We extracted total RNA using the miRNeasy Mini Kit, prepared libraries using the Hieff NGS Ultima Dual-mode mRNA kit and generated 150 bp paired-end reads on an Illumina NovaSeq 6000. We assembled transcripts de novo with Trinity and clustered them at 95% sequence identity using CD-HIT-EST (-c 0.95 -n 10 -aS 0.90 -aL 0.90 -G 1 -g 1), retaining the mapping between representative transcripts and original gene units and recording ambiguities arising from clustering across genes (Grabherr et al., 2011; Li and Godzik, 2006). We quantified transcript abundance from quality-filtered read pairs using Salmon 1.10.3 with automatic library type detection and the validateMappings, seqBias and gcBias options enabled (Patro et al., 2017). Using Trinity gene units as the units of analysis, we summarised counts and effective lengths with tximport (countsFromAbundance = “no”) and imported them into DESeq2 (Soneson et al., 2016).

We retained genes with counts of ≥10 in at least three libraries. We fitted negative binomial models in DESeq2 with experimental group as the predictor (design ∼condition) and used Wald tests for three contrasts: 12 h versus control, 24 h versus control and 24 h versus 12 h (Love et al., 2014). We adjusted *P*-values separately for each contrast using the Benjamini–Hochberg (BH) procedure to control the false discovery rate (FDR) (Benjamini and Hochberg, 1995). We defined differentially expressed genes (DEGs) by FDR <0.05 and |log_2_FC| ≥1, using unshrunken estimates of log_2_ fold change (log_2_FC). We flagged candidates with FDR <0.05 but |log_2_FC| <1 separately and excluded them from DEG totals. We applied the variance-stabilising transformation (VST, blind = TRUE) to counts and used the 500 genes with the highest variance after transformation for principal component analysis (PCA), centring each variable without scaling to unit variance. We calculated pairwise Pearson correlations between libraries using VST values for all tested genes and clustered libraries by average linkage using Euclidean distances. To assess sensitivity to library composition, we omitted each library in turn and re-estimated normalisation and model parameters while retaining the same set of genes. Table S2 contains the gene-level count matrix for all nine libraries. Table S3 reports expression changes across all three contrasts for genes meeting the DEG criteria in at least one contrast.

### Functional annotation and enrichment analysis

We used TransDecoder to predict open reading frames (ORFs) encoding at least 50 amino acids, selected representative ORFs using Swiss-Prot homology and translated them using the standard genetic code (NCBI translation table 1; Slabodnick et al., 2017). We used eggNOG-mapper 2.1.13, eggNOG 5.0.2 and DIAMOND 2.1.24 for functional annotation and homology searches (Huerta-Cepas et al., 2019; Buchfink et al., 2021; Cantalapiedra et al., 2021). For the initial DIAMOND searches, we used the sensitive and iterate options and retained the top three matches at an E-value threshold of 0.00001. We combined eggNOG, KOfam and DeepKOALA annotations to assign candidate KEGG Orthology (KO) identifiers. We used the full-sequence or domain scoring mode specified for each KOfam model and required a score of at least 50% of the model-specific threshold and E ≤10^−5^. For DeepKOALA (release 202610), we used the full model for complete ORFs and the frag model for partial or internal ORFs and retained only predictions that met the corresponding confidence threshold and carried an asterisk (Aramaki et al., 2020; Yu et al., 2026). We searched Pfam 38.2 with HMMER 3.4 using family-specific gathering thresholds (--cut_ga) (Eddy, 2011; Paysan-Lafosse et al., 2025). Ciliate homologues required E ≤10^−10^, ≥30% sequence identity and ≥50% coverage of both sequences. We applied the same annotation rules across groups and recorded conflicting isoform annotations and clustering ambiguities. Table S4 links gene identifiers to functional annotations, representative proteins and reference transcripts.

We propagated valid Gene Ontology (GO) annotations from eggNOG to parent terms in the 26 July 2026 ontology along is_a and part_of relationships (Gene Ontology Consortium, 2023). After excluding obsolete terms and the three ontology roots, we classified genes under the 30 non-empty direct is_a children of the roots (Fig. 3A). We counted distinct genes per term, allowing a gene to contribute to multiple categories. We mapped KO identifiers to KEGG reference pathways (Kanehisa et al., 2023). For each contrast, the enrichment background comprised genes with a valid adjusted *P*-value, evidence of ciliate homology and no ambiguous clustering across genes. GO analysis additionally required a representative protein and valid GO annotation. KEGG analysis required a reference pathway assignment and no conflicting KO assignments among isoforms. In the order of contrasts specified above, the GO backgrounds contained 5165, 5149 and 5165 genes and the KEGG backgrounds contained 6667, 6651 and 6667 genes. We restricted testing to GO terms with 10–500 background genes and KEGG pathways with 5–2000 background genes (412 pathways per contrast and direction). We tested upregulated and downregulated DEGs separately using one-tailed hypergeometric tests. We applied BH correction separately for each contrast, direction and database, including tested terms with no overlap with the foreground set. We report terms with FDR <0.05 and at least three supporting genes and examined gene overlap among terms. For each contrast and direction, we corrected jointly across the three GO categories. Table S5 summarises GO classifications. Table S6 reports significant GO and KEGG enrichment and separately identifies exploratory KEGG results for genes upregulated at 24 h relative to 12 h, using nominal P<0.05 without a minimum overlap requirement and reporting the corresponding adjusted values.

**Fig. 1.**
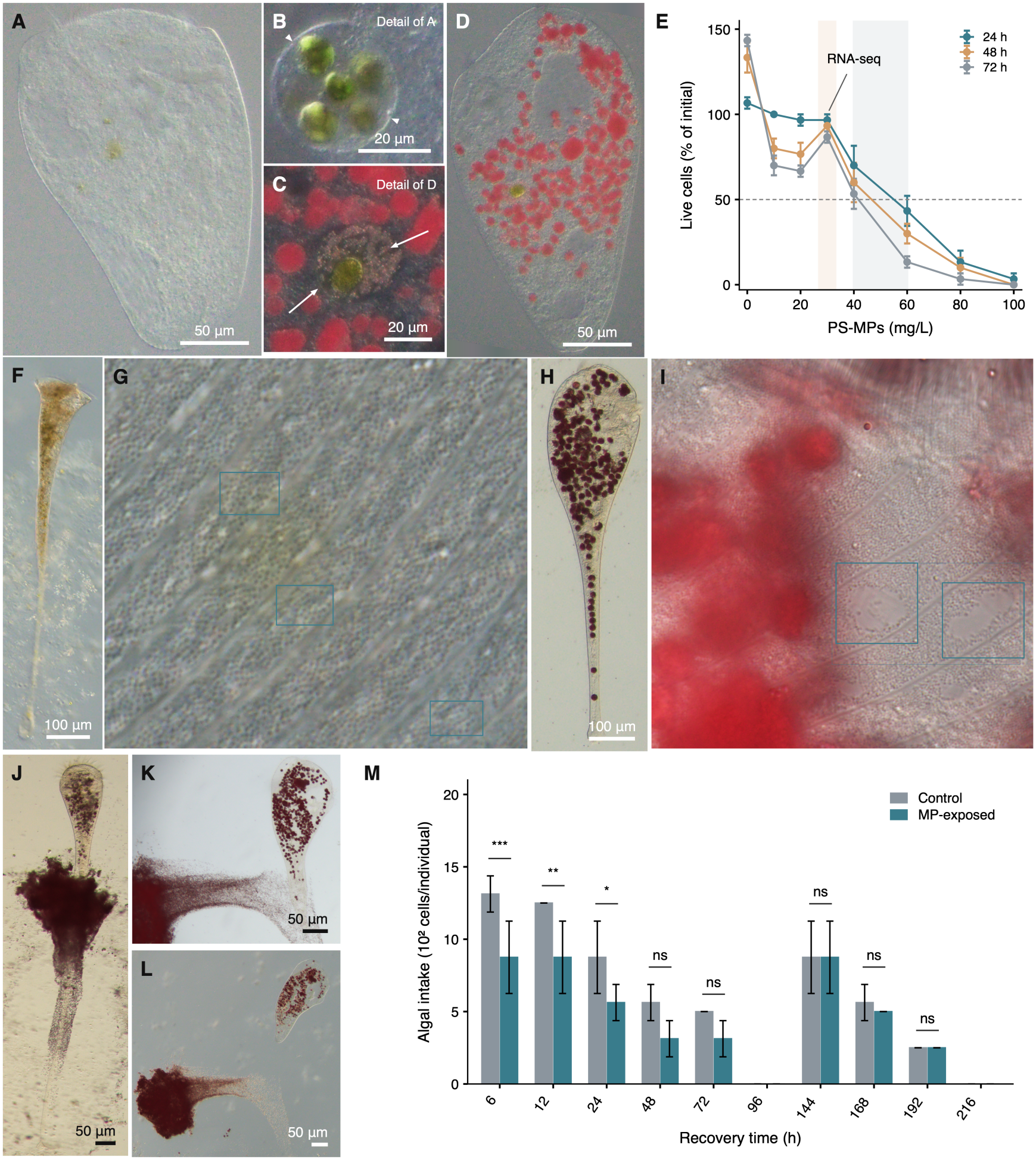
Microplastic ingestion, population growth, cortical organisation, adhesive sheath formation and feeding recovery in *Stentor roeselii*. (A–D) Cells and food vacuoles in controls (A,B) and exposed cells (C,D). Arrowheads in B and arrows in C indicate food vacuole boundaries. (E) Relative live cell abundance at different PS-MP concentrations (means±s.e.m., *n*=3). (F–I) Cortical organisation in control (F,G) and exposed (H,I) cells. Boxes highlight local patterns of cortical granules. (J–L) Cell extending from a transparent adhesive sheath (J) and empty sheaths attached to the substratum (K,L). (M) Algal intake per ciliate after removal of external microplastics (means±s.d., four replicates per treatment at each time point). Algae were added again at 120 h. Symbols compare groups at each recovery time. Bars show intake at 6, 12, 24, 48, 72, 144, 168 and 192 h. Unless otherwise indicated, exposed cells received 30 mg/L PS-MPs. \**P*<0.05, \*\**P*<0.01, \*\*\**P*<0.001. ns, not significant. Scale bars: 20 μm (B,C), 50 μm (A,D,J–L) and 100 μm (F,H).

**Fig. 2.**
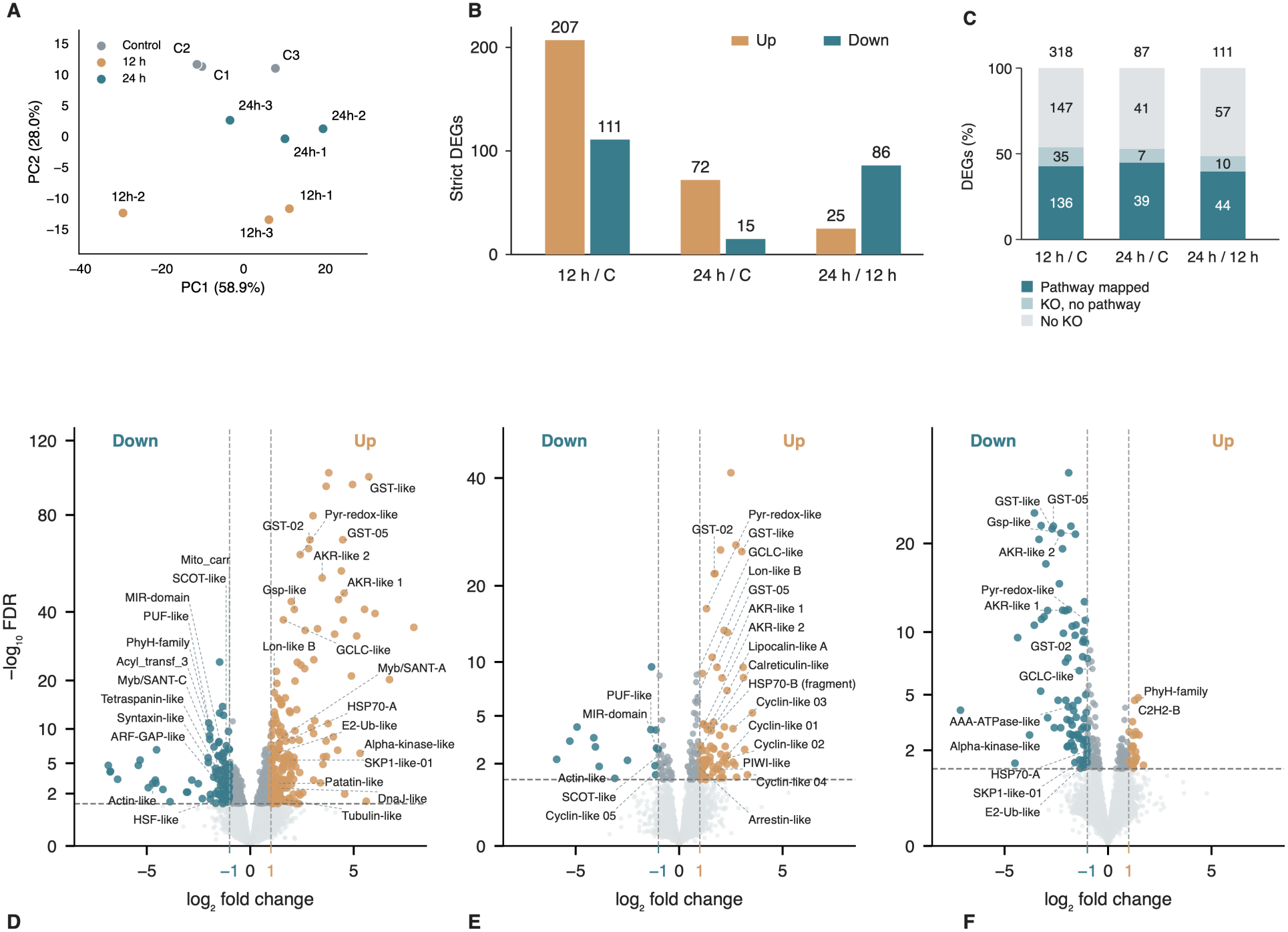
Transcriptomic variation and differential gene expression during microplastic exposure. (A) Principal component analysis of the 500 most variable genes across nine RNA-seq libraries. (B) Numbers of upregulated and downregulated genes. (C) KEGG annotation coverage of differentially expressed genes (DEGs). (D–F) Volcano plots for 12 h versus control, 24 h versus control and 24 h versus 12 h, respectively. Orange and teal indicate upregulated and downregulated DEGs, respectively (BH FDR<0.05 and |log_2_FC|≥1). Dark grey indicates FDR<0.05 and |log_2_FC|<1, and light grey indicates FDR≥0.05. Vertical dashed lines mark log_2_FC=±1. The ordinate shows square-root-transformed −log_10_(FDR) with ticks labelled on the original scale. Dashed lines connect selected gene labels to their data points. Tables S1 and S2 provide library quality metrics and gene counts for A. Table S3 lists DEGs across the three contrasts (B,D–F), and Table S4 provides the functional annotations used in C.

**Fig. 3.**
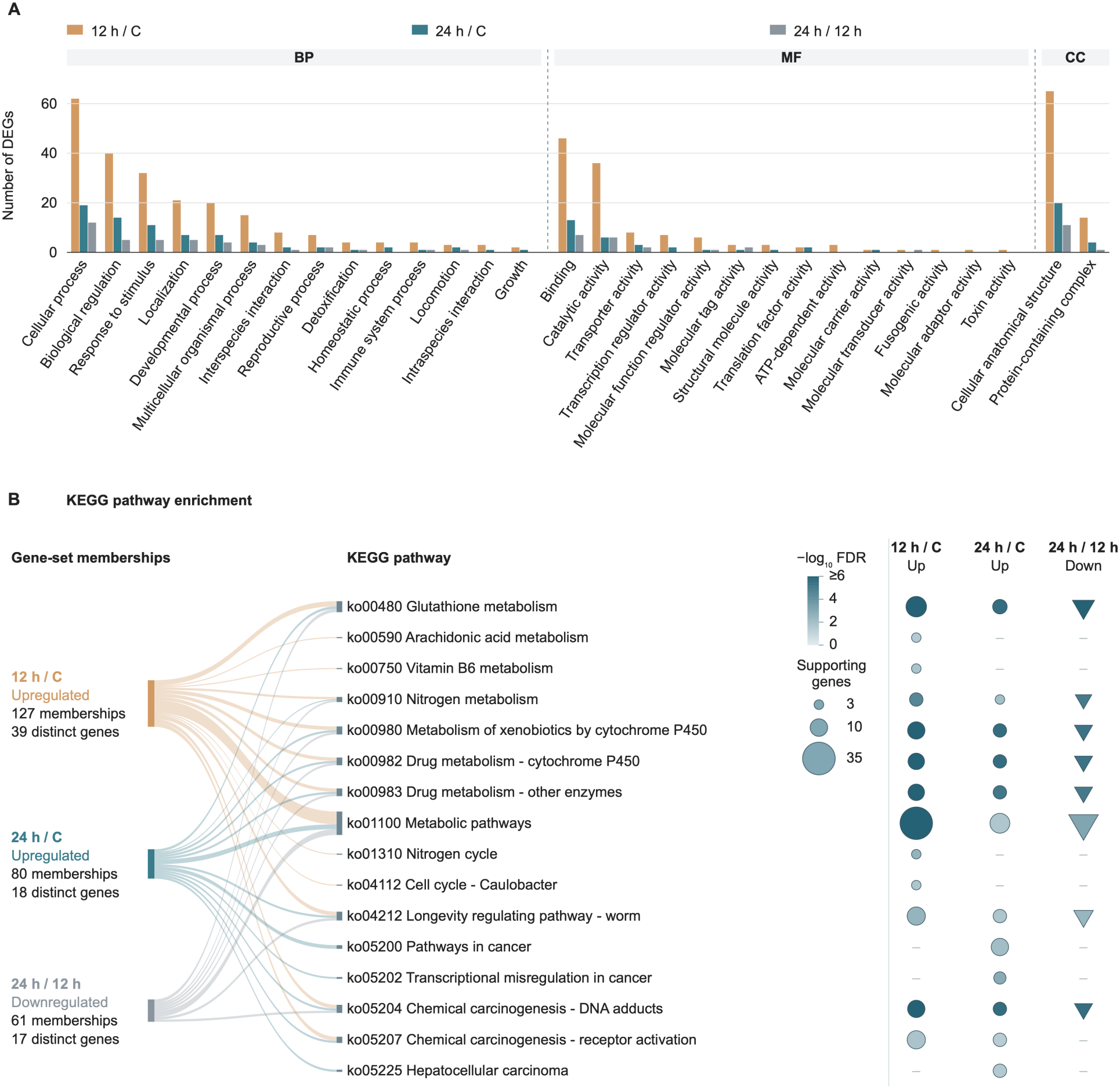
Functional classification and pathway enrichment of differentially expressed genes. (A) GO classifications for 12 h versus control, 24 h versus control and 24 h versus 12 h. Bars show gene counts. Genes can contribute to multiple categories. BP, biological process. MF, molecular function. CC, cellular component. (B) KEGG pathways enriched in the indicated sets of upregulated and downregulated genes (BH FDR<0.05, ≥3 supporting genes). Ribbon width indicates the number of gene–pathway assignments. Symbol size represents the number of supporting genes and colour represents −log_10_(FDR), capped at 6. Circles and inverted triangles denote upregulated and downregulated gene sets, respectively. Blank positions indicate that enrichment criteria were not met. Table S5 lists the counts and gene identifiers for panel A. Panel B includes only terms classified as significant in Table S6.

### Co-expression modules and homology-based functional associations

Among genes without ambiguous clustering across genes, we selected the 10,000 with the largest finite, positive median absolute deviations in VST expression for signed weighted gene co-expression network analysis (WGCNA; Langfelder and Horvath, 2008). We used biweight midcorrelation (bicor, maxPOutliers = 0.1), a soft-thresholding power of 9, a minimum module size of 30, deepSplit = 2 and a module merging threshold of 0.2. We retained all non-grey modules across three computational blocks. We tested the association of each module eigengene with experimental group using the one-way ANOVA F-statistic. Exact permutation *P*-values were based on all 1680 ways of assigning nine libraries to three groups of three. We applied BH correction across 48 modules. We rebuilt the network after omitting each library in turn, keeping the gene set and network parameters fixed. We assessed agreement between partitions using the adjusted Rand index (ARI; Hubert and Arabie, 1985). For each original module, we used its maximum Jaccard similarity to any reconstructed module to assess membership stability. For KEGG and Pfam separately, we applied one-tailed hypergeometric tests and global BH correction across all module–term combinations, retaining terms with a global FDR <0.05 and at least three supporting genes. ‘Other’ in Fig. 4D summarises separate tests for the remaining modules.

**Fig. 4.**
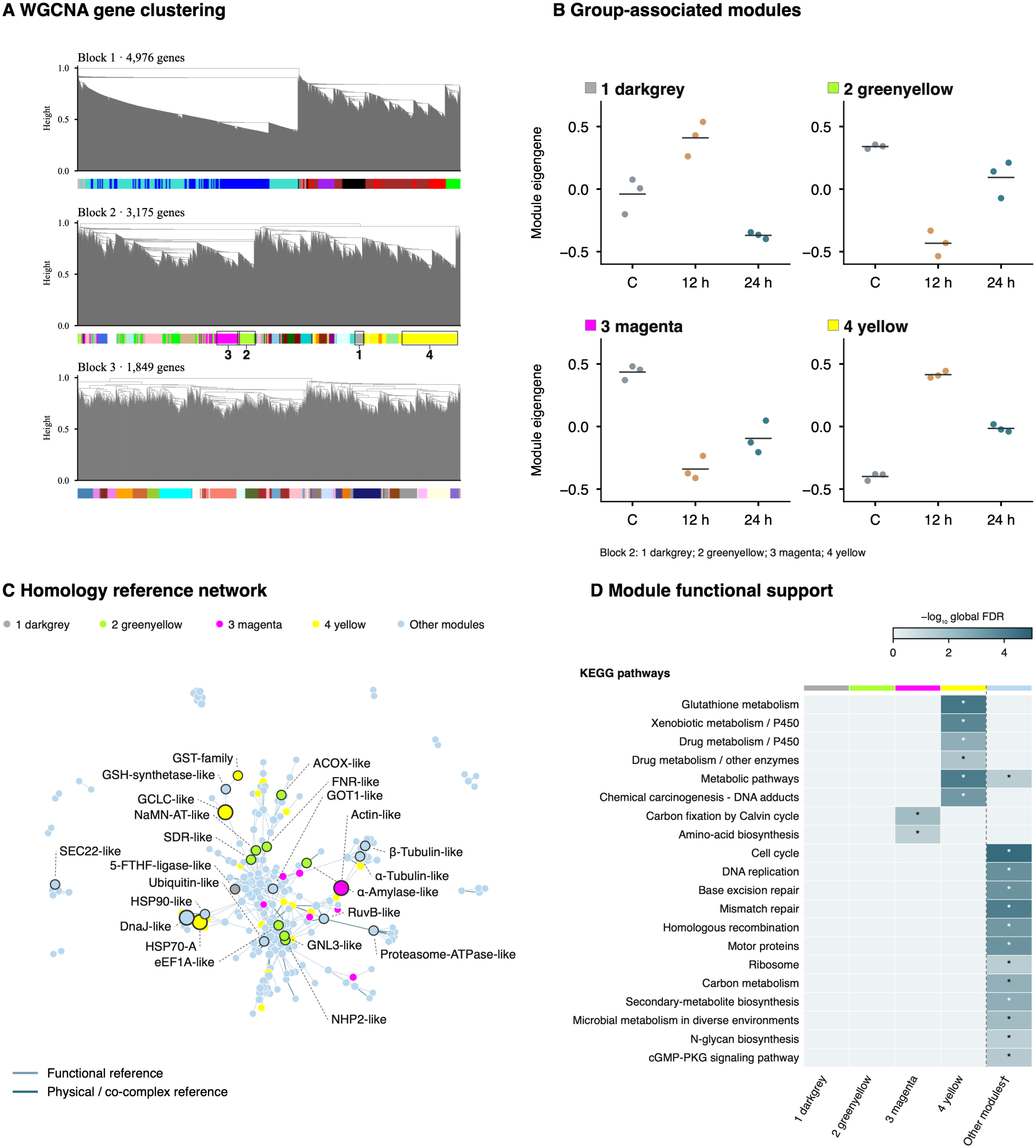
Co-expression modules and functional associations. (A) WGCNA dendrograms and module assignments for three computational blocks. Labels 1–4 mark contiguous segments of block 2. (B) Eigengene values for the four modules significantly associated with treatment. Points represent libraries and horizontal bars represent group means. (C) STRING functional associations mapped by homology from *Tetrahymena thermophila*. Nodes are coloured by module, with other modules in light blue. Edges denote associations inferred from the reference species, including physical associations or membership of the same complex. They do not establish interactions in *Stentor roeselii*. (D) KEGG enrichment by module. Colour represents −log_10_(global FDR), capped at 5. Asterisks indicate FDR<0.05 and ≥3 supporting genes. For each pathway under Other, the minimum FDR across the corresponding individually tested modules is shown. Table S7 lists gene assignments to the modules in A and C. Table S8 reports the tests of module association with treatment (B), and Table S9 lists significant module enrichment results, including the KEGG pathways in D.

For module enrichment, we restricted the backgrounds to network genes meeting the KEGG criteria above (2395 genes) or having direct Pfam matches, ciliate homology support and unambiguous clustering (4164 genes). We tested terms with 5–2000 background genes, including all module–term pairs with zero overlap. Separate global corrections covered 17,808 tests for 371 KEGG pathways and 15,552 tests for 324 Pfam terms across 48 modules. Tables S7, S8 and S9 report gene membership, module associations with treatment and functional enrichment, respectively.

We mapped STRING v12 functional associations from *Tetrahymena thermophila* SB210 (taxon 312017) using unique reciprocal best hits (Szklarczyk et al., 2023). We ran DIAMOND in both directions (--very-sensitive --max-target-seqs 25 --max-hsps 1), requiring a unique highest bit score in each direction and excluding ambiguous mappings due to shared proteins or clustering across genes. Matches required ≥30% identity, ≥50% coverage in both directions and E ≤10^−10^. We retained associations with a combined score ≥700 for which both genes were included in WGCNA. We assessed sensitivity at score thresholds of 400 and 900 and by requiring the best bit score in each direction to be at least 1.05 times the second-best score. We labelled nodes by co-expression module and distinguished general functional associations from evidence of physical association or membership of the same complex in the reference species.

### Candidate gene selection and expression comparisons

Using homology and conserved domain annotations of representative ORFs, we selected 47 genes associated with membrane trafficking, the cytoskeleton, lipid metabolism, cell cycle regulation and homeostasis that met FDR <0.05 in at least one contrast. To examine candidates potentially involved in the formation of surface coverings, we screened 65 additional genes associated with precursor synthesis, glycan assembly or polysaccharide metabolism. We selected nine representatives using functional annotation, ciliate homology and conserved domains, without ranking by effect size or *P*-value. We also included five cell cycle candidates that did not reach statistical significance to compare different stages of the cycle. Table S10 reports expression statistics for the 61 distinct units in Fig. 5. Table S11 covers all 65 candidates screened for potential roles in the formation of surface coverings. Gene identifiers link these data to the count matrix (Table S2) and module assignments (Table S7). Significance was assessed using *P*-values adjusted across all tested genes within each contrast.

**Fig. 5.**
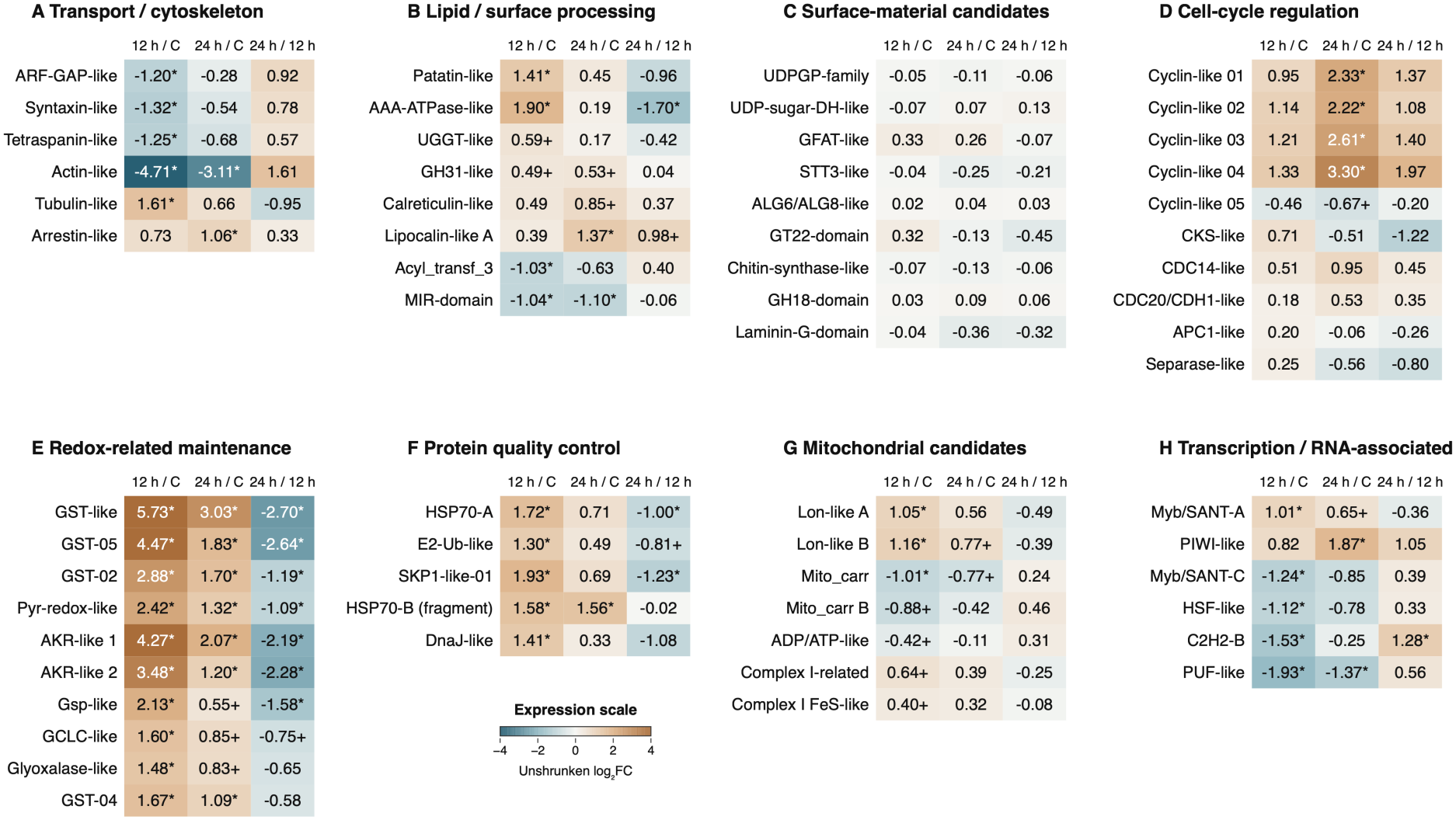
Expression changes in 61 candidate genes during microplastic exposure. (A) Membrane trafficking and cytoskeleton. (B) Lipid metabolism and glycoprotein processing. (C) Precursor synthesis, glycan assembly and polysaccharide metabolism. (D) Cell cycle regulation. (E) Redox homeostasis. (F) Protein quality control. (G) Mitochondrial function. (H) Transcriptional and RNA regulation. Columns show unshrunken log_2_FC values for 12 h versus control, 24 h versus control and 24 h versus 12 h, respectively. The colour scale spans −4 to 4, with outlying values shown in the corresponding endpoint colour. An asterisk indicates BH FDR<0.05 and | log_2_FC|≥1. A plus sign indicates BH FDR<0.05 and |log_2_FC|<1. Unmarked values have FDR≥0.05. Table S10 lists all 61 candidates by panel. The nine genes shown in C were selected from the 65 candidates in Table S11.

### RT-qPCR, antioxidant enzyme activities and lipid peroxidation

We measured the relative expression of *PhyH-family*, *SCOT-like*, *RNF213-like*, *Alpha-kinase-like*, *AKR-like 2* and *GST-05* by reverse transcription quantitative PCR (RT-qPCR) and compared the direction of change with that obtained by RNA sequencing (RNA-seq). Table S12 lists primer pairs and reference transcripts for the six targets and the reference gene. Functional annotations are given in Table S4. *RPL19* served as the reference gene. Table S12 documents a single-nucleotide mismatch and distinguishes the recorded *RNF213-like* reverse primer from the sequence matching the reference transcript (predicted amplicon length, 80 bp). The *RPL19* primer sequences derive from the design record and have not been independently verified against the synthesised pair.

We synthesised cDNA using Goldenstar RT6 reagent and performed amplification in 20 μl reactions containing BlasTaq 2× qPCR MasterMix on an ABI Q6 Pro instrument. Initial denaturation at 95°C for 3 min was followed by 40 cycles of 95°C for 15 s and 60°C for 1 min for annealing and extension. We normalised quantification cycle (Cq) values to ribosomal protein L19 (*RPL19*) and calculated relative expression by the 2^−ΔΔCq^ method using the mean control ΔCq for each target as the calibrator (Livak and Schmittgen, 2001). We followed the MIQE 2.0 guidelines in reporting assay information (Bustin et al., 2025).

We centrifuged samples at 16,000 × g for 15 min at 4°C and assayed catalase (CAT), glutathione peroxidase (GSH-PX) and superoxide dismutase (SOD) activities in the supernatants using Nanjing Jiancheng kits. We estimated malondialdehyde (MDA) content from absorbance at 532 nm in the thiobarbituric acid assay (Ohkawa et al., 1979; Janero, 1990) and determined protein concentration using the bicinchoninic acid assay (Smith et al., 1985). RT-qPCR and biochemical assays each included three independent biological replicates per group. We report means±s.e.m. For each endpoint, we used two-sided Welch’s *t*-tests for the three pairwise comparisons and adjusted *P*-values within that endpoint using Holm’s procedure (Welch, 1947; Holm, 1979). We tested ΔCq values for RT-qPCR and measured values for biochemical endpoints.

## Results

### Microplastic ingestion and egestion, net population growth, cell surface changes and feeding recovery

We observed microplastics and *Chlamydomonas reinhardtii* in the same food vacuoles of *Stentor roeselii* (Fig. 1A–D). Live imaging showed that vacuoles containing microplastics moved with cytoplasmic streaming, some reaching the vicinity of the posterior holdfast. Undigested particles aggregated within the vacuoles and were egested primarily through the cytoproct.

Live cell abundance at 24, 48 and 72 h reached 106.7%, 133.3% and 143.3% of the initial value in controls, compared with 96.7%, 93.3% and 86.7%, respectively, at 30 mg/L. The difference between groups widened with exposure duration. Between 40 and 100 mg/L, relative live cell abundance declined with increasing concentration, particularly at 48 and 72 h (Fig. 1E).

After 12 h at 30 mg/L, cortical granules were more sparsely distributed than in controls and locally disorganised (Fig. 1F–I). A transparent adhesive sheath, rarely seen under routine culture conditions, was discernible after approximately 6 h. Numerous particles adhered to the sheath at 12 and 24 h. Cells could extend out of the sheath, leaving the empty sheath and adhering particles on the substratum upon detachment (Fig. 1J–L).

After removal of external microplastics and refeeding with *C. reinhardtii*, mean algal intake per ciliate was 33.3%, 30.0% and 35.7% lower in previously exposed cells than in concurrent controls at 6, 12 and 24 h, respectively (Fig. 1M). Mean intake remained lower at 48 and 72 h, although the differences were no longer significant. After a second feeding at 120 h, both groups consumed an average of 8.75 × 10^2^ algal cells per ciliate at 144 h. The groups did not differ significantly at 168 or 192 h.

### Transcriptional responses and functional enrichment at different exposure durations

#### Variation among libraries and distribution of differentially expressed genes

RNA integrity numbers ranged from 7.4 to 8.9 and fragment mapping rates from 97.86% to 98.29% across the nine libraries (Table S1). Pairwise Pearson correlation coefficients ranged from 0.9445 to 0.9922. The first two principal components accounted for 58.9% and 28.0% of total variance, respectively. Libraries generally clustered by treatment, although the second 12 h replicate separated from the other two (Fig. 2A).

Of 26,218 genes tested, 207 were upregulated and 111 downregulated at 12 h relative to controls. At 24 h, the corresponding counts were 72 and 15. A direct comparison of the exposed groups identified 25 genes upregulated and 86 downregulated at 24 h relative to 12 h. The three contrasts yielded 377 unique DEGs (Fig. 2B, Table S3). When we omitted one library at a time, 69.8–93.7%, 44.8–92.0% and 60.4–96.4% of the original DEGs, respectively, retained the same direction of change and met the selection criteria.

#### Functional annotation and responses shared across exposure durations

Of the 26,218 genes tested, 25,694 had representative ORFs, corresponding to 25,682 non-redundant protein sequences. We assigned provisional KEGG Orthology (KO) identifiers to 193 of the 377 DEGs. Of these, 151 mapped to KEGG reference pathways and 42 did not (Kanehisa et al., 2023). Sequence homology and conserved domains allowed us to assign some of the remaining 184 DEGs without KO identifiers to protein families (Fig. 2C, Table S4).

At 12 h, genes involved in glutathione synthesis and detoxification, including *GCLC-like* and several glutathione S-transferase (GST) family members, were upregulated. Expression of Pirin-like, Epimerase-like A and carbonic anhydrase-related genes also increased. Downregulated genes included P450-like, PEPCK-like and TDH-like, along with *Actin-like*, *Tetraspanin-like* and *PUF-like*, which are associated with cell structure or RNA regulation (Fig. 2D).

At 24 h, expression of several GST genes, Pirin-like, Epimerase-like A and carbonic anhydrase-related genes remained above control levels, whereas expression of *Actin-like*, *PUF-like* and TDH-like remained below them. Four Cyclin-like genes were also upregulated (Fig. 2E). Of the 37 genes upregulated relative to controls at both times, 22, including several GST genes, showed lower expression at 24 h than at 12 h. By contrast, expression of *C2H2-B*, MFS-like and *PhyH-family* was higher at 24 h than at 12 h (Fig. 2F, Table S3).

#### Gene Ontology classification and enrichment of glutathione metabolism

We obtained valid GO annotations for 68, 20 and 14 DEGs in the 12 h versus control, 24 h versus control and 24 h versus 12 h contrasts, respectively (Fig. 3A, Table S5). Five genes upregulated at 12 h relative to controls were assigned to glutathione metabolic process (GO:0006749, FDR=0.0271). The genes upregulated relative to controls at 12 and 24 h were enriched for 13 and 12 KEGG pathways, respectively, and those downregulated at 24 h relative to 12 h were enriched for eight. Glutathione metabolism was significantly enriched in all three sets, with 14, 7 and 9 genes, respectively (FDR=2.28 × 10^−11^, 2.99 × 10^−6^ and 9.54 × 10^−9^, respectively) (Fig. 3B, Table S6). Some genes mapped to both glutathione metabolism and other pathways, including xenobiotic metabolism. Among genes upregulated at 24 h relative to 12 h, four KEGG terms had nominal *P*<0.05, but none remained significant after BH correction (Table S6).

### Co-expression modules associated with treatment and their functional profiles

Of 10,000 highly variable genes, 9825 were assigned to 48 non-grey modules. The darkgrey, greenyellow, magenta and yellow modules contained 83, 226, 288 and 667 genes, including 10, 29, 54 and 169 DEGs, respectively. All four module eigengenes were significantly associated with treatment (FDR=0.0429 for each). Mean eigengene values for darkgrey and yellow peaked at 12 h. At 24 h, the darkgrey mean fell below the control value, whereas the yellow mean remained above it. The greenyellow mean declined at 12 h and approached the control value at 24 h. The magenta mean was lower than in controls at both times (Fig. 4A,B, Tables S7 and S8). Of the 184 DEGs without KO annotations, 179 entered the network and 118 belonged to these four modules. Leave-one-library-out analyses yielded adjusted Rand indices of 0.309–0.402 for the overall partition. Median Jaccard similarities for membership of individual modules ranged from 0.126 to 0.392 across the four modules. Using functional associations among *Tetrahymena thermophila* proteins in STRING v12 as a reference (Szklarczyk et al., 2023), we identified unique reciprocal best hits for the representative proteins of 1688 genes, including 20 DEGs. After applying the score and module inclusion criteria, the network mapped by homology comprised 252 nodes and 818 associations. Of these, 172 had evidence of physical association or membership of the same complex in the reference species. The network included candidates associated with glutathione metabolism, vesicle trafficking, the cytoskeleton and protein quality control, including *GCLC-like*, SEC22-like, *Actin-like*, *HSP70-A* and *DnaJ-like* (Fig. 4C).

Forty module–KEGG pathway combinations across 11 modules met the significance threshold (Fig. 4D, Table S9). The yellow module was enriched for glutathione metabolism (17 genes, global FDR=2.65 × 10^−5^) and for GST and aldo-keto reductase (AKR) domains. Pathways enriched in the magenta module included amino acid biosynthesis. No KEGG pathway was significantly enriched in darkgrey or greenyellow. Although the blue module contained 86 genes annotated to the cell cycle pathway (enrichment FDR=2.33 × 10^−6^), its eigengene was not significantly associated with treatment (FDR=0.799, Table S8).

### Expression of genes associated with membrane trafficking, lipid and carbohydrate metabolism and the cell cycle

#### Membrane trafficking and the cytoskeleton

At 12 h, *Syntaxin-like*, *ARF-GAP-like* and *Tetraspanin-like* were downregulated relative to controls (log_2_FC=−1.32, −1.20 and −1.25, respectively). *Tubulin-like* was upregulated at 12 h (log_2_FC=1.61), whereas *Actin-like* was downregulated at both 12 and 24 h (log_2_FC=−4.71 and −3.11, respectively). At 24 h, *Arrestin-like* was upregulated relative to controls (log_2_FC=1.06, FDR=0.0177). *Syntaxin-like* and *Actin-like* belonged to the magenta module, and *ARF-GAP-like* and *Tetraspanin-like* to greenyellow (Fig. 5A, Tables S7 and S10).

#### Lipid metabolism and carbohydrate synthesis and modification

At 12 h, *Patatin-like* was upregulated and *Acyl_transf_3* downregulated (log_2_FC=1.41 and −1.03, respectively). Neither differed significantly from controls at 24 h. A candidate encoding an MIR domain was downregulated at both times. *AAA-ATPase-like* was upregulated at 12 h and downregulated at 24 h relative to 12 h. *Lipocalin-like A* was upregulated at 24 h relative to controls (Fig. 5B, Table S10).

Among candidates associated with glycoprotein processing and folding, expression exceeded control levels for *UGGT-like* at 12 h, *Calreticulin-like* at 24 h and *GH31-like* at both times. All increases were less than twofold (FDR<0.05, Fig. 5B). A separate screen of 65 candidates involved in precursor synthesis (14), glycan assembly (29) or polysaccharide metabolism (22) detected no significant differences in any contrast (FDR≥0.05, Table S11). Fig. 5C shows nine representative genes.

#### Cell cycle regulation

At 24 h, *Cyclin-like 01–04* were upregulated relative to controls (log_2_FC=2.22–3.30), whereas expression of *Cyclin-like 05*, which had a complete ORF and both Cyclin_N and Cyclin_C domains, decreased (log_2_FC=−0.67, FDR=0.0094). None of these five genes differed significantly between 12 h and controls or between 24 and 12 h. *CKS-like*, *CDC14-like*, *CDC20/CDH1-like*, *APC1-like* and *Separase-like* showed no significant differences in any contrast (Fig. 5D, Table S10). The suffixes 01–05 distinguish expression units recovered by assembly.

### Temporal responses of genes associated with redox regulation, protein quality control and metabolism

#### Glutathione metabolism and carbonyl detoxification

All 10 candidates in Fig. 5E belonged to the yellow module and showed higher expression than in controls at both times. Eight showed significantly lower expression at 24 h than at 12 h (FDR<0.05, Tables S7 and S10). Relative to controls, log_2_FC values for *GST-like* and *GST-05* declined from 5.73 and 4.47 at 12 h to 3.03 and 1.83 at 24 h, respectively. Values for *AKR-like 1* and *AKR-like 2* fell from 4.27 and 3.48 to 2.07 and 1.20, respectively. For *GCLC-like*, encoding a putative catalytic subunit of glutamate–cysteine ligase, log_2_FC was 1.60 at 12 h and 0.85 at 24 h (FDR=4.72 × 10^−38^ and 2.17 × 10^−9^, respectively).

#### Molecular chaperones and the ubiquitin system

*HSP70-A*, *DnaJ-like*, *E2-Ub-like* and *SKP1-like-01* were upregulated relative to controls only at 12 h (log_2_FC=1.72, 1.41, 1.30 and 1.93, respectively). Expression of *HSP70-A*, *SKP1-like-01* and *E2-Ub-like* was significantly lower at 24 h than at 12 h, whereas *DnaJ-like* did not differ significantly between exposure times. Unlike *HSP70-A*, the *HSP70-B* fragment was upregulated at both times (Fig. 5F, Table S10).

#### Mitochondrial proteases, metabolite carriers and respiratory chain components

Both mitochondrial protease candidates, *Lon-like A* and *Lon-like B*, were upregulated at 12 h. Only *Lon-like B* remained significantly above control levels at 24 h. Expression of the carrier candidate *Mito_carr* was lower than in controls at 12 and 24 h (log_2_FC=−1.01 and −0.77, respectively). *Mito_carr B* and *ADP/ATP-like* showed lower expression only at 12 h (log_2_FC=−0.88 and −0.42, respectively). Two respiratory complex I candidates, *Complex I-related* and *Complex I FeS-like*, showed increased expression at 12 h (log_2_FC=0.64 and 0.40, FDR=0.0015 and 0.047, respectively). Both Lon-like genes belonged to the yellow module and both *Mito_carr* genes to magenta (Fig. 5G, Tables S7 and S10).

#### Transcriptional and RNA regulation

At 12 h, *Myb/SANT-A* was upregulated, whereas *Myb/SANT-C*, *C2H2-B* and *HSF-like* were downregulated. At 24 h, *Myb/SANT-A* expression remained above control levels and *C2H2-B* expression increased relative to 12 h. Among candidates associated with RNA regulation, *PUF-like* was downregulated at both times and *PIWI-like* was upregulated only at 24 h relative to controls. The representative ORFs of *Myb/SANT-C*, *HSF-like* and *PIWI-like* were incomplete (Fig. 5H, Table S10).

### Comparison of RT-qPCR and RNA-seq estimates and changes in biochemical indicators of redox status

At 12 h, RT-qPCR and RNA-seq agreed on the direction of change relative to controls for five of six targets (Fig. 6A–F). RT-qPCR showed a significant decrease in *PhyH-family* expression and significant increases in *Alpha-kinase-like*, *AKR-like 2* and *GST-05* expression. Mean relative expression of *RNF213-like* increased, but the difference was not significant. Mean *SCOT-like* expression exceeded the control value, contrary to the decrease detected by RNA-seq, with substantial within-group variation and no significant difference. Mean relative expression of *AKR-like 2* and *GST-05* declined from 9.54 and 43.25 at 12 h to 1.69 and 4.22 at 24 h, respectively. Only *GST-05* differed significantly between exposure times and remained significantly above control levels at 24 h. CAT and GSH-PX activities were significantly higher at 12 h than in controls or at 24 h. Neither activity differed significantly between controls and the 24 h group. Mean SOD activity was higher in both exposed groups than in controls, but no pairwise difference was significant. Mean MDA content was highest at 24 h, and only the difference between this group and controls was significant (Fig. 6G–J).

**Fig. 6.**
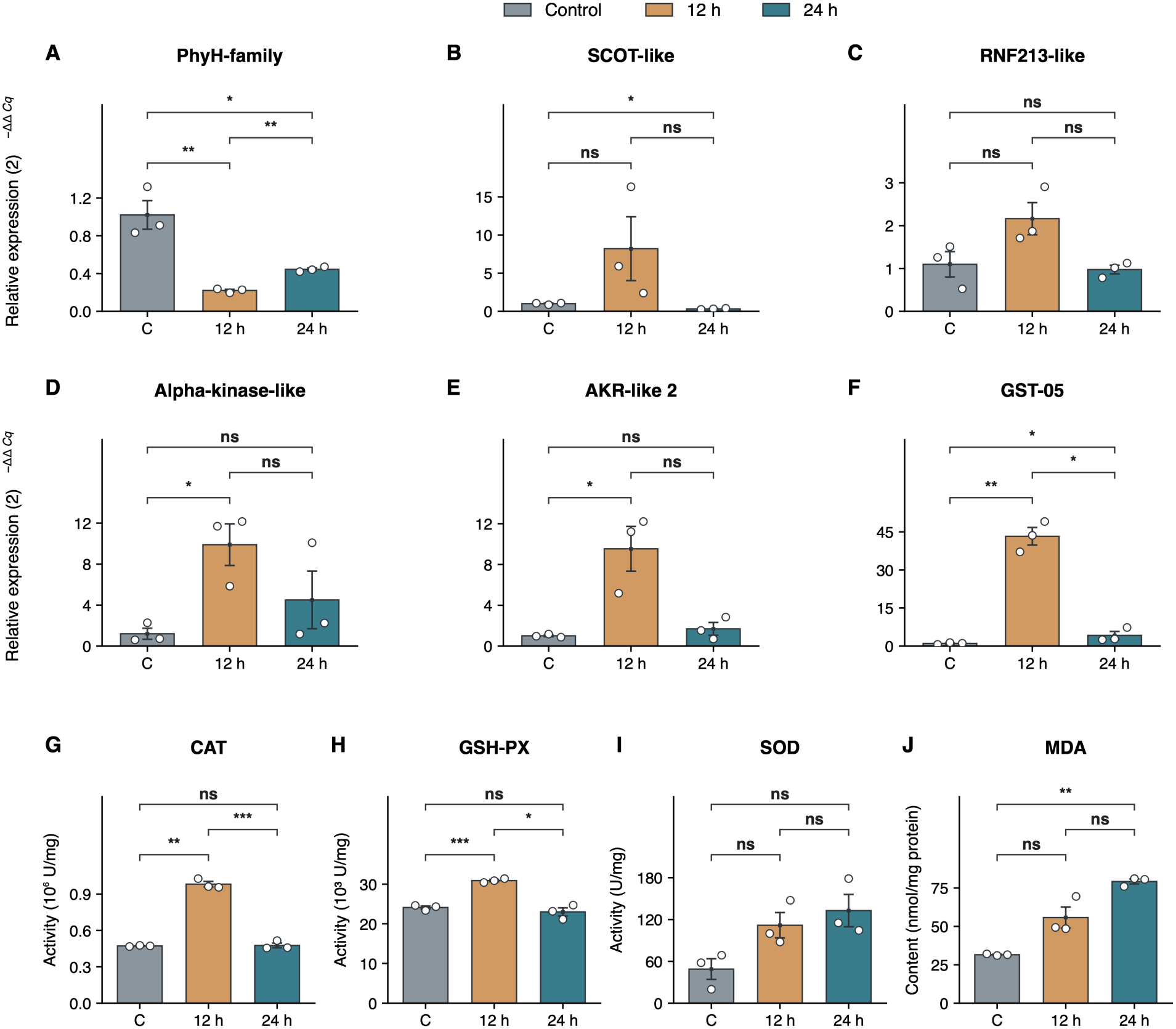
Relative expression measured by RT-qPCR and biochemical responses to microplastic exposure. (A –F) Relative expression of *PhyH-family*, *SCOT-like*, *RNF213-like*, *Alpha-kinase-like*, *AKR-like 2* and *GST-05*, respectively, normalised to *RPL19* using the 2^−ΔΔCq^ method. (G–I) CAT, GSH-PX and SOD activities, respectively. (J) MDA content. Bars show means±s.e.m. Points represent independent biological replicates (*n*=3 per group). Pairwise comparisons used two-sided Welch’s *t*-tests on ΔCq values (A–F) or measured values (G–J), with Holm correction within each panel. Adjusted *P*-values: \**P*<0.05, \*\**P*<0.01, \*\*\**P*<0.001, \*\*\*\**P*<0.0001. ns, not significant. Primer sequences for A–F and the reference gene are given in Table S12.

## Discussion

*Stentor roeselii* aggregated ingested microplastics within food vacuoles and egested them primarily through the cytoproct. Yet continued exposure altered the arrangement of cortical granules, induced the formation of a transparent adhesive sheath and suppressed net population growth. Feeding recovery also lagged after removal of external microplastics (Fig. 1). Transcriptomic and biochemical analyses revealed distinct temporal responses associated with membrane trafficking, cytoskeletal remodelling, membrane lipid metabolism, protein quality control and redox regulation (Figs 2–6). In highly compartmentalised unicellular filter feeders, food vacuole membrane turnover and the renewal of cellular structures share several regulatory mechanisms (Kissmehl et al., 2002, 2007; Sugita et al., 2009; Guerrier et al., 2017). We therefore propose that sustained processing of particles resistant to digestion may disrupt the coordination of endomembrane remodelling and homeostatic regulation, with consequences for nutrient acquisition by individual cells and for population growth (Fig. 7).

**Fig. 7.**
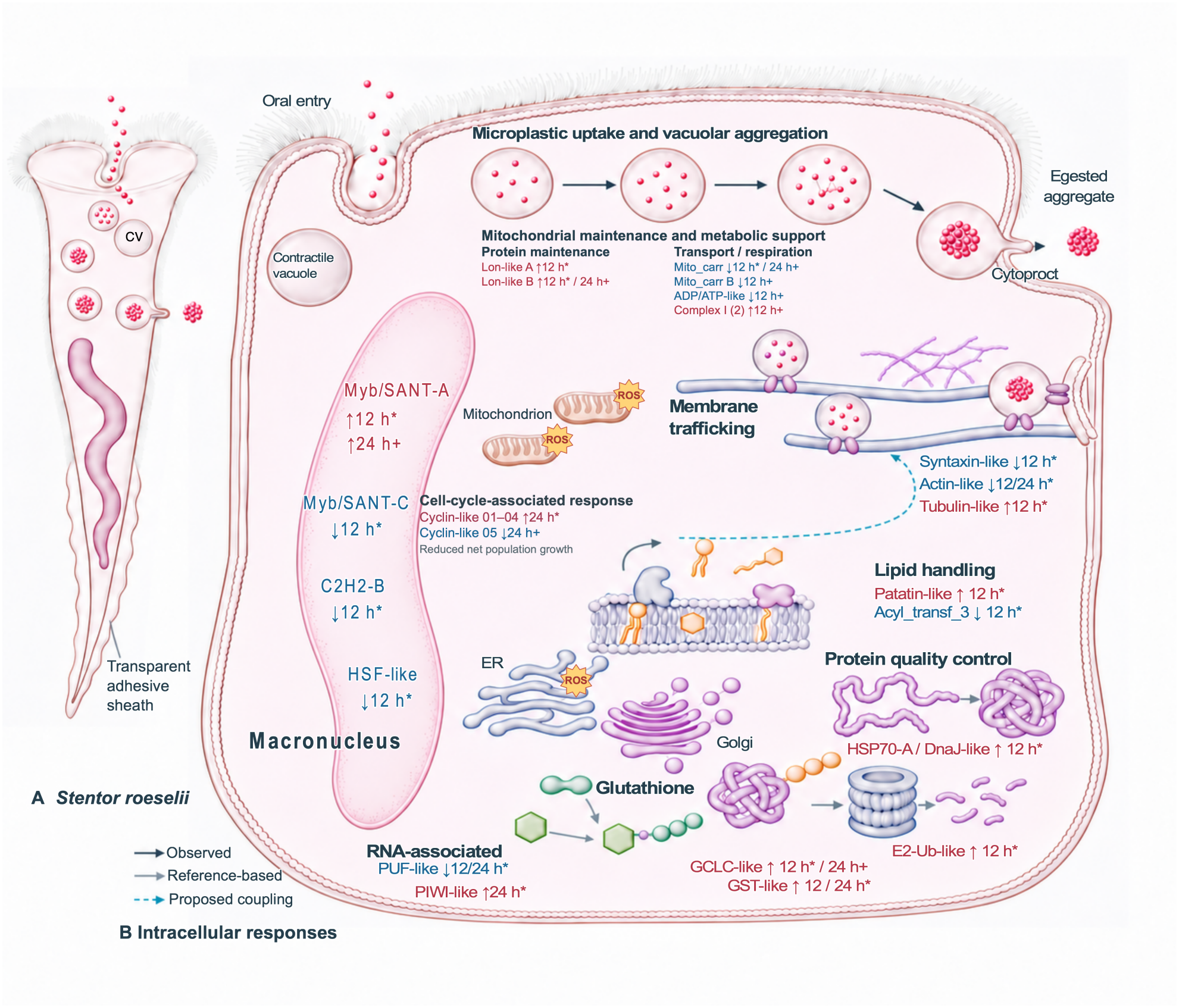
Conceptual model of microplastic processing and cellular responses in *Stentor roeselii*. (A) Transparent adhesive sheath and particle retention at the cell surface. (B) Microplastic ingestion, egestion and associated cellular responses. Red particles represent 1 μm PS-MPs. Black arrows indicate observed processes, grey arrows indicate processes supported by studies in other species and dashed blue arrows indicate proposed functional links. Red and blue gene labels denote increased and decreased transcript abundance relative to controls, respectively. An asterisk indicates BH FDR<0.05 and |log_2_FC|≥1. A plus sign indicates BH FDR<0.05 and |log_2_FC|<1. Complex I (2) denotes two complex I candidates. Gene labels adjacent to organelles reflect functional annotations. The subcellular localisation of the corresponding proteins and reactive oxygen species was not measured directly. Expression changes and adjusted P-values for the genes shown in B are provided in Table S10.

### Intracellular aggregation and surface retention of microplastics

In *S. roeselii*, we traced aggregate formation to the food vacuoles before egestion, which occurred primarily through the cytoproct (Fig. 1A–D). *Sterkiella* sp. can embed ingested polyethylene microplastics in egested material (Bermúdez et al., 2021). In *Tetrahymena pyriformis*, microplastics can aggregate further after egestion, forming clusters that are difficult for the cells to ingest again (Perkins et al., 2025). Thus, feeding and egestion by some ciliates can alter the aggregation state of microplastics and potentially their bioavailability in water.

Microplastics also accumulated on a transparent adhesive sheath that formed around exposed *S. roeselii* but was rarely seen in routine cultures. When cells detached, many particles remained on the empty sheath attached to the substratum (Fig. 1J–L). As attached *S. roeselii* can secrete a mucous lorica (Tartar, 1961; Küppers and Claps, 2016), we hypothesise that microplastic exposure stimulated the release of secretory material. Despite the conspicuous sheath, none of the 65 candidates for precursor synthesis, glycan assembly or polysaccharide metabolism differed significantly in any contrast (Table S11). Fig. 5C shows nine examples. In *T. thermophila*, mature mucocysts store secretory products for release by regulated exocytosis upon stimulation. Distinct molecular mechanisms govern mucocyst biogenesis and maturation versus docking and exocytosis (Kaur et al., 2017; Kuppannan et al., 2022). This separation of synthesis and release may help explain the limited transcriptional response in *S. roeselii*. The sheath was already visible before the first transcriptomic sampling, leaving open the possibility of release from pre-existing stores, an earlier transient transcriptional response or both.

Several candidates associated with glycoprotein processing and carbohydrate modification did, however, respond to exposure. Expression of *UGGT-like* increased at 12 h and that of *Calreticulin-like* at 24 h. *GH31-like* expression exceeded control levels at both times, whereas *Acyl_transf_3* was significantly downregulated at 12 h (Fig. 5B). In the eukaryotic endoplasmic reticulum, UDP-glucose:glycoprotein glucosyltransferase (UGGT) recognises incompletely folded glycoproteins and reglucosylates their N-glycans. This enables renewed binding to lectin chaperones such as calreticulin during glycoprotein folding and quality control (Hebert et al., 1997; Tannous et al., 2015). GH31 family members hydrolyse glycosidic bonds in diverse carbohydrate substrates (Arumapperuma et al., 2023), whereas some bacterial AT3 family members acylate extracellular polysaccharides and cell surface glycoconjugates (Pearson et al., 2020). The substrate of *Acyl_transf_3* in *S. roeselii* is unknown, precluding a direct link between its downregulation and sheath formation. We propose that renewal of the surface covering during microplastic exposure may involve both the release of stored material and adjustments to glycoprotein processing and quality control along the secretory pathway.

### Food vacuole membrane turnover and cell surface remodelling

After 12 h of exposure, cortical granules in *S. roeselii* were more sparsely distributed than in controls and locally disorganised (Fig. 1F–I). These granules normally form longitudinal bands between adjacent rows of somatic cilia (Küppers and Claps, 2016). In the congener *Stentor coeruleus*, bands of cortical pigment granules alternate with longitudinal microtubule bundles (Huang and Pitelka, 1973). Disrupting β-tubulin expression in this species causes misorientation, fragmentation and loss of continuity of cortical microtubule rows (Slabodnick et al., 2014). In *S. roeselii*, the change in granule arrangement coincided with upregulation of *Tubulin-like* at 12 h, whereas *Actin-like* was downregulated at both 12 and 24 h (Fig. 5A). Given the role of microtubules in maintaining cortical patterning in *Stentor*, we suggest that induction of *Tubulin-like* may reflect remodelling of the cortical cytoskeleton to maintain its integrity during exposure.

Cytoskeletal components that maintain cortical organisation also contribute to food vacuole membrane recycling. In *Paramecium*, some membrane retrieved at the cytoproct travels along microtubular ribbons to the cytopharynx for reuse in new food vacuoles (Allen and Fok, 1980; Schroeder et al., 1990). In *T. thermophila*, Rab-labelled vesicles move along microtubules between the cytoproct and oral apparatus, and actin polymerisation contributes to food vacuole formation and membrane retrieval during egestion (Williams et al., 2006; Sugita et al., 2009; Turkewitz and Bright, 2011). The localisation of distinct syntaxins to digestive compartments and cortical regions in *Paramecium* further implicates regulated membrane fusion in intracellular digestion, egestion and secretion (Kissmehl et al., 2007). In *S. roeselii*, the opposing changes in *Tubulin-like* and *Actin-like* expression at 12 h coincided with downregulation of *Syntaxin-like*, *ARF-GAP-like* and *Tetraspanin-like*. *Syntaxin-like* and *Actin-like* belonged to the same co-expression module (magenta) (Figs 4B and 5A, Tables S7 and S10). Because both membrane recycling and cortical maintenance depend on cytoskeletal dynamics, we propose that changes in the demand for membrane supply and retrieval during sustained microplastic processing may also affect cortical renewal.

Renewal of the cell surface also involves selective trafficking of membrane proteins and regulation of membrane lipid composition. In *S. roeselii*, *Patatin-like* was significantly upregulated at 12 h and *Arrestin-like* at 24 h (Fig. 5A,B). Some patatin family proteins have lipid acyl hydrolase activity that can contribute to membrane lipid remodelling (Rydel et al., 2003). In yeast, certain arrestins regulate the protein composition of the cell surface by directing the endocytosis and sorting of plasma membrane proteins (Lin et al., 2008). We therefore suggest that adjustments to membrane protein sorting and lipid metabolism may accompany membrane turnover during exposure.

### Sustained transcriptional responses in glutathione metabolism and lipid peroxidation

Membrane lipid renewal during microplastic exposure may also reflect oxidative damage and repair. We observed significant upregulation of *Patatin-like* at 12 h and significantly higher malondialdehyde (MDA) content than in controls at 24 h (Figs 5B and 6J). One member of the patatin family, calcium-independent phospholipase A_2_β (iPLA_2_β), helps remove damaged membrane lipids by selectively hydrolysing peroxidised phospholipids (Sun et al., 2021; Chen et al., 2021). Lipid peroxidation also generates reactive aldehydes, including MDA and 4-hydroxynonenal (4-HNE), that can damage macromolecules (Ayala et al., 2014). Timely removal of these reactive carbonyl compounds is therefore important for cellular homeostasis.

Although the number of DEGs relative to controls fell from 318 at 12 h to 87 at 24 h, glutathione metabolism remained significantly enriched among upregulated genes at both times (Figs 2B and 3B). Expression of *GCLC-like* and several GST and AKR family members declined between 12 and 24 h but remained above control levels (Fig. 5E, Table S10). RT-qPCR confirmed this pattern for *GST-05* (Fig. 6F). Glutamate–cysteine ligase catalyses the rate-limiting step in de novo glutathione (GSH) synthesis (Biterova and Barycki, 2009; Lu, 2013). Some GSTs and AKRs metabolise lipid peroxidation products such as 4-HNE through GSH conjugation and carbonyl reduction, respectively (Hubatsch et al., 1998; Zhong et al., 2009). We previously found that microplastics also induced several GST and AKR genes in *S. coeruleus* (Wang et al., 2026). Removal of reactive carbonyl compounds through complementary metabolic pathways may thus be a defence shared by these *Stentor* species.

Unlike the sustained induction of carbonyl detoxification genes, catalase (CAT) and glutathione peroxidase (GSH-PX) activities rose significantly at 12 h but returned close to control levels by 24 h, when MDA content was significantly elevated (Fig. 6G–J). In mussels, exposure to polystyrene microplastics increased reactive oxygen species production alongside the activities of antioxidant enzymes and enzymes involved in GSH metabolism (Paul-Pont et al., 2016). In *Caenorhabditis elegans*, increased GST activity likewise coincided with elevated indicators of lipid peroxidation (Soares et al., 2023). CAT and GSH-PX remove peroxides, whereas some GSTs and AKRs metabolise the reactive aldehydes generated downstream. We suggest that *S. roeselii* may still need to remove these products after the initial rise in antioxidant enzyme activities subsides.

### Temporal differences in protein quality control and mitochondrial metabolic responses

Reactive aldehydes can alter protein conformation and activity through covalent modification (Ayala et al., 2014), linking aldehyde detoxification to the maintenance of proteostasis during oxidative stress. In *S. coeruleus*, we previously observed concurrent induction of genes associated with carbonyl detoxification, molecular chaperones and the ubiquitin system during microplastic exposure (Wang et al., 2026). In *S. roeselii*, these responses diverged as exposure continued. *HSP70-A*, *E2-Ub-like* and *SKP1-like-01* belonged to the yellow module together with several GST and AKR genes, and all were upregulated at 12 h. By 24 h, expression of the first three genes had declined significantly and no longer differed significantly from controls, whereas several GST and AKR genes remained elevated (Figs 4B and 5E,F, Tables S7 and S10). Thus, induction of chaperone and ubiquitin system genes was concentrated early in exposure, while the response of carbonyl detoxification genes persisted.

Chaperone-mediated protein quality control may also contribute to cytoskeletal maintenance during exposure. In *Tetrahymena*, HSP70 and HSP90 homologues form complexes with tubulin and localise to the cilia and cortex (Williams and Nelsen, 1997). We observed concurrent upregulation of *HSP70-A* and *Tubulin-like* at 12 h in *S. roeselii*, when cortical granule arrangement also changed (Figs 1F–I and 5A,F). Although *HSP70-A* expression fell significantly by 24 h, transcript abundance for the *HSP70-B* fragment remained above control levels (Fig. 5F). The association of chaperones with tubulin suggests that the early chaperone response may involve the folding and assembly of cytoskeletal proteins.

Mitochondrial function depends on both chaperone-assisted folding and removal of damaged proteins. Mitochondrial Lon protease selectively degrades oxidatively damaged aconitase, helping to maintain mitochondrial proteostasis and metabolic function (Bota and Davies, 2002). In *S. roeselii*, both Lon-like genes clustered with glutathione metabolism genes in the yellow module and were upregulated at 12 h. Only *Lon-like B* remained significantly above control levels at 24 h (Figs 4B and 5G, Tables S7 and S10).

Two respiratory complex I genes showed modest increases early in exposure, whereas *Mito_carr*, a mitochondrial metabolite carrier candidate in the same magenta module as *Actin-like* and *Syntaxin-like*, was downregulated at both times (Figs 4B and 5G). Different mitochondrial carriers mediate the exchange of organic acids, nucleotides or amino acids across membranes (Palmieri, 2014). The decline in *Mito_carr* expression may reflect an adjustment in metabolite exchange between mitochondria and the cytosol. Its unknown substrate specificity and the opposing changes in respiratory chain transcripts preclude an inference about mitochondrial energy supply.

### Structural renewal, the cell cycle and net population growth

Changes in subcellular organisation and homeostatic regulation may also affect proliferation in unicellular organisms. In *S. roeselii*, cortical granule arrangement and cytoskeletal gene expression changed within the first day of exposure. Suppression of net population growth became more apparent over the next 2 days. By 72 h, live cell abundance reached 143.3% of its initial value in controls and 86.7% at 30 mg/L (Fig. 1E–I). Microplastics also inhibited population growth in *T. pyriformis* (Perkins et al., 2025). In *T. thermophila* supplied with abundant food, however, 50 nm polystyrene nanoplastics had no significant inhibitory effect on growth (Li et al., 2025). Comparisons across species must therefore account for particle size and food availability.

In *Stentor*, division entails extensive, spatially ordered reconstruction of cellular structures alongside replication and segregation of genetic material. A key event is the development of an oral apparatus for the posterior daughter cell (Tartar, 1961; Slabodnick et al., 2014). In *S. coeruleus*, the RNA-binding protein Pumilio regulates oral regeneration, and reducing its expression results in a smaller regenerated oral apparatus (Sood et al., 2022). We found that *PUF-like* and *Actin-like* were downregulated at both exposure times in *S. roeselii* (Fig. 5A,H). Together with the altered arrangement of cortical granules, these observations raise the possibility that sustained microplastic processing affects structural reorganisation during division. Whether Pumilio has a comparable role in oral development during normal division in *S. roeselii* remains unknown.

Cyclin family members showed divergent expression patterns despite the suppression of net population growth. At 24 h, *Cyclin-like 01–04* were significantly upregulated relative to controls, whereas *Cyclin-like 05* was modestly downregulated (Fig. 5D). In *T. thermophila*, individual cyclins show marked phase specificity in expression (Zhang et al., 2023). Higher transcript abundance for some cyclins could therefore reflect altered cell cycle progression or a shift in the proportion of cells in different phases, without implying faster proliferation. None of the five Cyclin-like genes differed significantly between exposure times, and the blue module, although enriched for the cell cycle pathway, was not significantly associated with treatment (Figs 4D and 5D, Tables S8, S9 and S10). As live cell abundance depends on both division and death, we cannot attribute reduced net population growth to prolongation of a particular cell cycle phase.

Feeding and population growth rates in *S. roeselii* vary with algal diet (Kim et al., 2007). Although both groups received *C. reinhardtii* in our study, equal food availability need not translate into equal intake.

### Delayed feeding recovery and the physiological costs of sustained microplastic processing

In an independent recovery experiment, we removed external microplastics and fed *C. reinhardtii* to both groups at the same initial ciliate density. At each observation during the first day, mean algal intake per previously exposed ciliate was 30.0–35.7% lower than in concurrent controls. By 48 and 72 h, the differences were no longer significant (Fig. 1M). In *S. coeruleus*, we previously found that feeding recovered later than body colour after microplastic removal (Wang et al., 2026). Together, the two studies show that the effects of microplastics on nutrient acquisition can outlast external exposure.

In *Spirostomum ambiguum*, food vacuoles containing microplastics and remnants of digested yeast can persist for extended periods after co-ingestion (Nałęcz-Jawecki et al., 2021). We likewise observed microplastics and *C. reinhardtii* in the same food vacuoles in *S. roeselii* (Fig. 1C,D). Because some membrane retrieved during egestion is reused to form new food vacuoles (Allen and Fok, 2000), we hypothesise that delayed emptying of mixed vacuoles could postpone membrane retrieval and reuse, thereby affecting subsequent food vacuole formation.

Feeding recovery may depend on changes in cellular homeostasis during exposure as well as on particle residence time. At 24 h of exposure, expression of *Actin-like* and *Mito_carr* remained below control levels, whereas expression of several carbonyl detoxification genes and MDA content exceeded control levels (Figs 5A,E,G and 6J). These observations suggest that *S. roeselii* still faced demands for structural renewal and redox regulation before external microplastics were removed. Establishing whether these molecular responses persist during feeding recovery will require measurements after removal.

Ciliates transfer microbial organic matter to higher trophic levels through feeding. Both population abundance and individual feeding capacity influence this transfer (Sherr and Sherr, 1987; Calbet and Saiz, 2005). In *S. roeselii*, continued exposure suppressed net population growth, and individual algal intake remained temporarily below control levels after removal of external microplastics. Assessments of the potential effects of microplastics on trophic transfer in aquatic microbial food webs should therefore account for the time filter feeders take to recover their feeding capacity.

## Conclusions

As *Stentor roeselii* continued to ingest and egest microplastics, changes in cortical organisation and surface coverings accompanied divergent transcriptional responses in membrane trafficking, cytoskeletal remodelling and membrane lipid metabolism. The duration of the homeostatic responses varied. Induction of chaperone, ubiquitin system and mitochondrial protease genes predominated early in exposure, whereas expression of glutathione metabolism genes exceeded control levels at both times. Continued exposure suppressed net population growth, and feeding recovery lagged after removal of external microplastics. Our findings suggest that sustained processing of particles resistant to digestion places physiological demands on a highly compartmentalised unicellular filter feeder as it coordinates membrane turnover and structural renewal with the maintenance of homeostasis. The consequences for nutrient acquisition can persist beyond external exposure.

## List of symbols and abbreviations

AKR: aldo-keto reductase
BH: Benjamini–Hochberg
CAT: catalase
DEG: differentially expressed gene
FDR: false discovery rate
GO: Gene Ontology
GSH: glutathione
GSH-PX: glutathione peroxidase
GST: glutathione S-transferase
KEGG: Kyoto Encyclopedia of Genes and Genomes KO KEGG Orthology
log₂FC: log₂ fold change
MDA: malondialdehyde
NSF: N-ethylmaleimide-sensitive factor
ORF: open reading frame
PCA: principal component analysis
PS-MPs: polystyrene microplastics
RT-qPCR: reverse transcription quantitative polymerase chain reaction
SOD: superoxide dismutase
VST: variance-stabilising transformation
WGCNA: weighted gene co-expression network analysis

## Acknowledgements

The author thanks Chao Wang (Beijing Nowcoder Technology Co., Ltd.) for assistance with bioinformatic analyses.

## Author contributions (CRediT)

Yan Zhao: conceptualisation, investigation, validation, formal analysis, data curation, visualisation, funding acquisition, resources, supervision and writing.

## Data availability

The raw RNA-seq data have been submitted to the NCBI Sequence Read Archive (SRA). Accession numbers are pending. The reference datasets comprise 48,690 transcripts used for quantification and 25,682 non-redundant predicted proteins used for annotation. Table S4 links the genes tested to their transcript and protein identifiers. Repository accessions for these sequence datasets will be added once available.

## Use of AI tools

The author used OpenAI Codex to refine the language.

## References

Allen, R. D. (1974). Food vacuole membrane growth with microtubule-associated membrane transport in *Paramecium*. J. Cell Biol. 63, 904–922. 10.1083/jcb.63.3.904

Allen, R. D. and Fok, A. K. (1980). Membrane recycling and endocytosis in *Paramecium* confirmed by horseradish peroxidase pulse-chase studies. J. Cell Sci. 45, 131–145. 10.1242/jcs.45.1.131

Allen, R. D. and Fok, A. K. (2000). Membrane trafficking and processing in *Paramecium*. Int. Rev. Cytol. 198, 277–318. 10.1016/s0074-7696(00)98007-0

Aramaki, T., Blanc-Mathieu, R., Endo, H., Ohkubo, K., Kanehisa, M., Goto, S. and Ogata, H. (2020). KofamKOALA: KEGG Ortholog assignment based on profile HMM and adaptive score threshold. Bioinformatics 36, 2251–2252. 10.1093/bioinformatics/btz859

Arumapperuma, T., Li, J., Hornung, B., Madiedo Soler, N., Goddard-Borger, E. D., Terrapon, N. and Williams, S. J. (2023). A subfamily classification to choreograph the diverse activities within glycoside hydrolase family 31. J. Biol. Chem. 299, 103038. 10.1016/j.jbc.2023.103038

Ayala, A., Muñoz, M. F. and Argüelles, S. (2014). Lipid peroxidation: production, metabolism, and signaling mechanisms of malondialdehyde and 4-hydroxy-2-nonenal. Oxid. Med. Cell. Longev. 2014, 360438. 10.1155/2014/360438

Baldwin, A. K., Corsi, S. R. and Mason, S. A. (2016). Plastic debris in 29 Great Lakes tributaries: relations to watershed attributes and hydrology. Environ. Sci. Technol. 50, 10377–10385. 10.1021/acs.est.6b02917

Benjamini, Y. and Hochberg, Y. (1995). Controlling the false discovery rate: a practical and powerful approach to multiple testing. J. R. Stat. Soc. Ser. B 57, 289–300. 10.1111/j.2517-6161.1995.tb02031.x

Bermúdez, J. R., Metian, M., Oberhänsli, F., Taylor, A. and Swarzenski, P. W. (2021). Preferential grazing and repackaging of small polyethylene microplastic particles (≤5 μm) by the ciliate *Sterkiella* sp. Mar. Environ. Res. 166, 105260. 10.1016/j.marenvres.2021.105260

Biterova, E. I. and Barycki, J. J. (2009). Mechanistic details of glutathione biosynthesis revealed by crystal structures of Saccharomyces cerevisiae glutamate cysteine ligase. J. Biol. Chem. 284, 32700–32708. 10.1074/jbc.m109.025114

Bonifacino, J. S. and Glick, B. S. (2004). The mechanisms of vesicle budding and fusion. Cell 116, 153–166. 10.1016/s0092-8674(03)01079-1

Bota, D. A. and Davies, K. J. A. (2002). Lon protease preferentially degrades oxidized mitochondrial aconitase by an ATP-stimulated mechanism. Nat. Cell Biol. 4, 674–680. 10.1038/ncb836

Buchfink, B., Reuter, K. and Drost, H. G. (2021). Sensitive protein alignments at tree-of-life scale using DIAMOND. Nat. Methods 18, 366–368. 10.1038/s41592-021-01101-x

Bustin, S. A., Ruijter, J. M., van den Hoff, M. J. B., Kubista, M., Pfaffl, M. W., Shipley, G. L., Tran, N., Rödiger, S., Untergasser, A., Mueller, R., et al. (2025). MIQE 2.0: revision of the minimum information for publication of quantitative real-time PCR experiments guidelines. Clin. Chem. 71, 634–651. 10.1093/clinchem/hvaf043

Calbet, A. and Saiz, E. (2005). The ciliate–copepod link in marine ecosystems. Aquat. Microb. Ecol. 38, 157–167. 10.3354/ame038157

Cantalapiedra, C. P., Hernández-Plaza, A., Letunic, I., Bork, P. and Huerta-Cepas, J. (2021). eggNOG-mapper v2: functional annotation, orthology assignments, and domain prediction at the metagenomic scale. Mol. Biol. Evol. 38, 5825–5829. 10.1093/molbev/msab293

Chen, D., Chu, B., Yang, X., Liu, Z., Jin, Y., Kon, N., Rabadan, R., Jiang, X., Stockwell, B. R. and Gu, W. (2021). iPLA2β-mediated lipid detoxification controls p53-driven ferroptosis independent of GPX4. Nat. Commun. 12, 3644. 10.1038/s41467-021-23902-6

Codo, A. C., Romero-Pichardo, J. E., Wang, Z., Aufiero, M. A., Lazarov, T., Saitz Rojas, W., Walker, N. S., Nair, A., Cole, R. F., Adkins, S. et al. (2026). Polystyrene microplastic-induced pathophysiology is driven by disruption of efferocytosis. Immunity 59, 618–636.e11. 10.1016/j.immuni.2026.01.009

Dacks, J. B. and Field, M. C. (2018). Evolutionary origins and specialisation of membrane transport. Curr. Opin. Cell Biol. 53, 70–76. 10.1016/j.ceb.2018.06.001

Dolan, J. R. (1991). Microphagous ciliates in mesohaline Chesapeake Bay waters: estimates of growth rates and consumption by copepods. Mar. Biol. 111, 303–309. 10.1007/bf01319713

Eddy, S. R. (2011). Accelerated profile HMM searches. PLoS Comput. Biol. 7, e1002195. 10.1371/journal.pcbi.1002195

Fenchel, T. (1980). Suspension feeding in ciliated protozoa: Functional response and particle size selection. Microb. Ecol. 6, 1–11. 10.1007/BF02020370

Fok, A. K., Ueno, M. S., Azada, E. A. and Allen, R. D. (1987). Phagosomal acidification in *Paramecium*: effects on lysosomal fusion. Eur. J. Cell Biol. 43, 412–420. PMID 3622528.

Gene Ontology Consortium (2023). The Gene Ontology knowledgebase in 2023. Genetics 224, iyad031. 10.1093/genetics/iyad031

Goldblum, R. R., McClellan, M., White, K., Gonzalez, S. J., Thompson, B. R., Vang, H. X., Cohen, H., Higgins, L., Markowski, T. W., Yang, T. Y. et al. (2021). Oxidative stress pathogenically remodels the cardiac myocyte cytoskeleton via structural alterations to the microtubule lattice. Dev. Cell 56, 2252–2266.e6. 10.1016/j.devcel.2021.07.004

Grabherr, M. G., Haas, B. J., Yassour, M., Levin, J. Z., Thompson, D. A., Amit, I., Adiconis, X., Fan, L., Raychowdhury, R., Zeng, Q. et al. (2011). Full-length transcriptome assembly from RNA-Seq data without a reference genome. Nat. Biotechnol. 29, 644–652. 10.1038/nbt.1883

Guerrier, S., Plattner, H., Richardson, E., Dacks, J. B. and Turkewitz, A. P. (2017). An evolutionary balance: conservation vs innovation in ciliate membrane trafficking. Traffic 18, 18–28. 10.1111/tra.12450

Hebert, D. N., Zhang, J. X., Chen, W., Foellmer, B. and Helenius, A. (1997). The number and location of glycans on influenza hemagglutinin determine folding and association with calnexin and calreticulin. J. Cell Biol. 139, 613–623. 10.1083/jcb.139.3.613

Holm, S. (1979). A simple sequentially rejective multiple test procedure. Scand. J. Stat. 6, 65–70.

Huang, B. and Pitelka, D. R. (1973). The contractile process in the ciliate, Stentor coeruleus. I. The role of microtubules and filaments. J. Cell Biol. 57, 704–728. 10.1083/jcb.57.3.704

Hubatsch, I., Ridderström, M. and Mannervik, B. (1998). Human glutathione transferase A4-4: an Alpha class enzyme with high catalytic efficiency in the conjugation of 4-hydroxynonenal and other genotoxic products of lipid peroxidation. Biochem. J. 330, 175–179. 10.1042/bj3300175

Hubert, L. and Arabie, P. (1985). Comparing partitions. J. Classif. 2, 193–218. 10.1007/BF01908075

Huerta-Cepas, J., Szklarczyk, D., Heller, D., Hernández-Plaza, A., Forslund, S. K., Cook, H., Mende, D. R., Letunic, I., Rattei, T., Jensen, L. J. et al. (2019). eggNOG 5.0: a hierarchical, functionally and phylogenetically annotated orthology resource based on 5090 organisms and 2502 viruses. Nucleic Acids Res. 47, D309–D314. 10.1093/nar/gky1085

Janero, D. R. (1990). Malondialdehyde and thiobarbituric acid-reactivity as diagnostic indices of lipid peroxidation and peroxidative tissue injury. Free Radic. Biol. Med. 9, 515–540. 10.1016/0891-5849(90)90131-2

Kaloyianni, M., Bobori, D. C., Xanthopoulou, D., Malioufa, G., Sampsonidis, I., Kalogiannis, S., Feidantsis, K., Kastrinaki, G., Dimitriadi, A., Koumoundouros, G. et al. (2021). Toxicity and Functional Tissue Responses of Two Freshwater Fish after Exposure to Polystyrene Microplastics. Toxics 9, 289. 10.3390/toxics9110289

Kanehisa, M., Furumichi, M., Sato, Y., Kawashima, M. and Ishiguro-Watanabe, M. (2023). KEGG for taxonomy-based analysis of pathways and genomes. Nucleic Acids Res. 51, D587–D592. 10.1093/nar/gkac963

Kaur, H., Sparvoli, D., Osakada, H., Iwamoto, M., Haraguchi, T. and Turkewitz, A. P. (2017). An endosomal syntaxin and the AP-3 complex are required for formation and maturation of candidate lysosome-related secretory organelles (mucocysts) in *Tetrahymena thermophila*. Mol. Biol. Cell 28, 1551–1564. 10.1091/mbc.e17-01-0018

Kim, Y.-O., Chang, M., Ka, S.-K. and Han, M.-S. (2007). Grazing on algae and growth of the freshwater heterotrich ciliate *Stentor roeselii*. J. Freshw. Ecol. 22, 361–363. 10.1080/02705060.2007.9665061

Kissmehl, R., Froissard, M., Plattner, H., Momayezi, M. and Cohen, J. (2002). NSF regulates membrane traffic along multiple pathways in *Paramecium*. J. Cell Sci. 115, 3935–3946. 10.1242/jcs.00079

Kissmehl, R., Schilde, C., Wassmer, T., Danzer, C., Nuehse, K., Lutter, K. and Plattner, H. (2007). Molecular identification of 26 syntaxin genes and their assignment to the different trafficking pathways in *Paramecium*. Traffic 8, 523–542. 10.1111/j.1600-0854.2007.00544.x

Kloepper, T. H., Kienle, C. N. and Fasshauer, D. (2007). An Elaborate Classification of SNARE Proteins Sheds Light on the Conservation of the Eukaryotic Endomembrane System. Mol. Biol. Cell 18, 3463–3471. 10.1091/mbc.e07-03-0193

Kuppannan, A., Jiang, Y.-Y., Maier, W., Liu, C., Lang, C. F., Cheng, C.-Y., Field, M. C., Zhao, M., Zoltner, M. and Turkewitz, A. P. (2022). A novel membrane complex is required for docking and regulated exocytosis of lysosome-related organelles in *Tetrahymena thermophila*. PLoS Genet. 18, e1010194. 10.1371/journal.pgen.1010194

Küppers, G. C. and Claps, M. C. (2016). Diversity of freshwater ciliates (Protista) from Argentina. Rev. Bras. Zoociênc. 17, 41–62. https://periodicos.ufjf.br/index.php/zoociencias/article/view/24629

Langfelder, P. and Horvath, S. (2008). WGCNA: an R package for weighted correlation network analysis. BMC Bioinformatics 9, 559. 10.1186/1471-2105-9-559

Li, A., Yuan, F., Li, L., Gu, J., Zhang, Y., Li, F., Tang, T. and Liu, F. (2025). Interactions between nanoplastics and *Tetrahymena thermophila*: Low toxicity vs. potential biodegradation. Chemosphere 373, 144166. 10.1016/j.chemosphere.2025.144166

Li, W. and Godzik, A. (2006). Cd-hit: a fast program for clustering and comparing large sets of protein or nucleotide sequences. Bioinformatics 22, 1658–1659. 10.1093/bioinformatics/btl158

Lin, C. H., MacGurn, J. A., Chu, T., Stefan, C. J. and Emr, S. D. (2008). Arrestin-related ubiquitin-ligase adaptors regulate endocytosis and protein turnover at the cell surface. Cell 135, 714–725. 10.1016/j.cell.2008.09.025

Liu, Y. Y., Liu, J., Guo, Y., Zhang, Q., Cao, A. and Wang, H. (2025). Interactions between polystyrene nanoparticles and human intestinal epithelial Caco-2 cells. NanoImpact 38, 100559. 10.1016/j.impact.2025.100559

Livak, K. J. and Schmittgen, T. D. (2001). Analysis of relative gene expression data using real-time quantitative PCR and the 2−ΔΔCT method. Methods 25, 402–408. 10.1006/meth.2001.1262

Love, M. I., Huber, W. and Anders, S. (2014). Moderated estimation of fold change and dispersion for RNA-seq data with DESeq2. Genome Biol. 15, 550. 10.1186/s13059-014-0550-8

Lu, S. C. (2013). Glutathione synthesis. Biochim. Biophys. Acta 1830, 3143–3153. 10.1016/j.bbagen.2012.09.008

Lynn, D. H. (2008). The Ciliated Protozoa: Characterization, Classification, and Guide to the Literature, 3rd ed. Dordrecht: Springer. 10.1007/978-1-4020-8239-9

Matsushita, K., Morrell, C. N., Mason, R. J. A., Yamakuchi, M., Khanday, F. A., Irani, K. and Lowenstein, C. J. (2005). Hydrogen peroxide regulation of endothelial exocytosis by inhibition of N-ethylmaleimide sensitive factor. J. Cell Biol. 170, 73–79. 10.1083/jcb.200502031

Nałęcz-Jawecki, G., Chojnacka, J., Wawryniuk, M. and Drobniewska, A. (2021). Influence of nano-and small microplastics on ciliated protozoan Spirostomum ambiguum (Müller, 1786) Ehrenberg, 1835. *Water* 13, 2857. 10.3390/w13202857

Nozawa, Y. (2011). Adaptive regulation of membrane lipids and fluidity during thermal acclimation in Tetrahymena. Proc. Jpn. Acad. Ser. B Phys. Biol. Sci. 87, 450–462. 10.2183/pjab.87.450

Ohkawa, H., Ohishi, N. and Yagi, K. (1979). Assay for lipid peroxides in animal tissues by thiobarbituric acid reaction. Anal. Biochem. 95, 351–358. 10.1016/0003-2697(79)90738-3

Palmieri, F. (2014). Mitochondrial transporters of the SLC25 family and associated diseases: a review. J. Inherit. Metab. Dis. 37, 565–575. 10.1007/s10545-014-9708-5

Patro, R., Duggal, G., Love, M. I., Irizarry, R. A. and Kingsford, C. (2017). Salmon provides fast and bias-aware quantification of transcript expression. Nat. Methods 14, 417–419. 10.1038/nmeth.4197

Paul-Pont, I., Lacroix, C., González Fernández, C., Hégaret, H., Lambert, C., Le Goïc, N., Frère, L., Cassone, A. L., Sussarellu, R., Fabioux, C. et al. (2016). Exposure of marine mussels *Mytilus* spp. to polystyrene microplastics: Toxicity and influence on fluoranthene bioaccumulation. Environ. Pollut. 216, 724–737. 10.1016/j.envpol.2016.06.039

Paysan-Lafosse, T., Andreeva, A., Blum, M., Chuguransky, S. R., Grego, T., Pinto, B. L., Salazar, G. A., Bileschi, M. L., Llinares-López, F., Meng-Papaxanthos, L. et al. (2025). The Pfam protein families database: embracing AI/ML. Nucleic Acids Res. 53, D523–D534. 10.1093/nar/gkae997

Pearson, C. R., Tindall, S. N., Herman, R., Jenkins, H. T., Bateman, A., Thomas, G. H., Potts, J. R. and van der Woude, M. W. (2020). Acetylation of surface carbohydrates in bacterial pathogens requires coordinated action of a two-domain membrane-bound acyltransferase. mBio 11, e01364–20. 10.1128/mbio.01364-20

Perkins, D. M., Müller, H. L., Grünewald, S., Reiss, J., Restrepo-Sulez, K., Robertson, A. and Perna, A. (2025). Microplastic ingestion by an aquatic ciliate: functional response, modulation, and reduced population growth. Sci. Total Environ. 963, 178272. 10.1016/j.scitotenv.2024.178272

Plattner, H. (2022). Ciliate research: From myth to trendsetting science. J. Eukaryot. Microbiol. 69, e12926. 10.1111/jeu.12926

Qian, N., Zhao, R., Chan, K. Y., Vuong, V. G., Gao, X., Zhao, Z., LaCour, R. A., Dai, Y., Stapleton, P. A., Yan, B. et al. (2026). Intrinsic physicochemical activity at microplastic–water interfaces. Nature 658, 650–657. 10.1038/s41586-026-11141-y

Rydel, T. J., Williams, J. M., Krieger, E., Moshiri, F., Stallings, W. C., Brown, S. M., Pershing, J. C., Purcell, J. P. and Alibhai, M. F. (2003). The crystal structure, mutagenesis, and activity studies reveal that patatin is a lipid acyl hydrolase with a Ser-Asp catalytic dyad. Biochemistry 42, 6696–6708. 10.1021/bi027156r

Sakai, J., Li, J., Subramanian, K., Mondal, S., Bajrami, B., Hattori, H., Jia, Y., Dickinson, B., Zhong, J., Ye, K. et al. (2012). Reactive Oxygen Species-Induced Actin Glutathionylation Controls Actin Dynamics in Neutrophils. Immunity 37, 1037–1049. 10.1016/j.immuni.2012.08.017

Schroeder, C. C., Fok, A. K. and Allen, R. D. (1990). Vesicle transport along microtubular ribbons and isolation of cytoplasmic dynein from *Paramecium*. J. Cell Biol. 111, 2553–2562. 10.1083/jcb.111.6.2553

Sherr, E. B. and Sherr, B. F. (1987). High rates of consumption of bacteria by pelagic ciliates. Nature 325, 710–711. 10.1038/325710a0

Slabodnick, M. M., Ruby, J. G., Dunn, J. G., Feldman, J. L., DeRisi, J. L. and Marshall, W. F. (2014). The kinase regulator Mob1 acts as a patterning protein for *Stentor* morphogenesis. PLoS Biol. 12, e1001861. 10.1371/journal.pbio.1001861

Slabodnick, M. M., Ruby, J. G., Reiff, S. B., Swart, E. C., Gosai, S., Prabakaran, S., Witkowska, E., Larue, G. E., Fisher, S., Freeman, R. M. et al. (2017). The macronuclear genome of *Stentor coeruleus* reveals tiny introns in a giant cell. Curr. Biol. 27, 569–575. 10.1016/j.cub.2016.12.057

Smith, P. K., Krohn, R. I., Hermanson, G. T., Mallia, A. K., Gartner, F. H., Provenzano, M. D., Fujimoto, E. K., Goeke, N. M., Olson, B. J. and Klenk, D. C. (1985). Measurement of protein using bicinchoninic acid. Anal. Biochem. 150, 76–85. 10.1016/0003-2697(85)90442-7

Soares, G. C., Müller, L., Josende, M. E. and Ventura-Lima, J. (2023). Biochemical and physiological effects of multigenerational exposure to spheric polystyrene microplastics in *Caenorhabditis elegans*. Environ. Sci. Pollut. Res. 30, 69307–69320. 10.1007/s11356-023-27162-3

Soneson, C., Love, M. I. and Robinson, M. D. (2016). Differential analyses for RNA-seq: transcript-level estimates improve gene-level inferences [version 2]. F1000Res 4, 1521. 10.12688/f1000research.7563.2

Sood, P., Lin, A., Yan, C., McGillivary, R., Diaz, U., Makushok, T., Nadkarni, A. V., Tang, S. K. Y. and Marshall, W. F. (2022). Modular, cascade-like transcriptional program of regeneration in *Stentor*. eLife 11, e80778. 10.7554/elife.80778

Sugita, M., Nakano, K., Sato, M., Toyooka, K. and Numata, O. (2009). The roles of actin cytoskeleton and microtubules for membrane recycling of a food vacuole in *Tetrahymena thermophila*. Cell Motil. Cytoskeleton 66, 371–377. 10.1002/cm.20374

Sun, W.-Y., Tyurin, V. A., Mikulska-Ruminska, K., Shrivastava, I. H., Anthonymuthu, T. S., Zhai, Y.-J., Pan, M.-H., Gong, H.-B., Lu, D.-H., Sun, J. et al. (2021). Phospholipase iPLA2β averts ferroptosis by eliminating a redox lipid death signal. Nat. Chem. Biol. 17, 465–476. 10.1038/s41589-020-00734-x

Szklarczyk, D., Kirsch, R., Koutrouli, M., Nastou, K., Mehryary, F., Hachilif, R., Gable, A. L., Fang, T., Doncheva, N. T., Pyysalo, S. et al. (2023). The STRING database in 2023: protein–protein association networks and functional enrichment analyses for any sequenced genome of interest. Nucleic Acids Res. 51, D638–D646. 10.1093/nar/gkac1000

Tannous, A., Patel, N., Tamura, T. and Hebert, D. N. (2015). Reglucosylation by UDP-glucose:glycoprotein glucosyltransferase 1 delays glycoprotein secretion but not degradation. Mol. Biol. Cell 26, 390–405. 10.1091/mbc.E14-08-1254

Tartar, V. (1961). The Biology of Stentor. New York: Pergamon Press.

Turkewitz, A. P. and Bright, L. J. (2011). A Rab-based view of membrane traffic in the ciliate *Tetrahymena thermophila*. Small GTPases 2, 222–226. 10.4161/sgtp.2.4.16706

Wang, J. and Sevier, C. S. (2016). Formation and reversibility of BiP protein cysteine oxidation facilitate cell survival during and post oxidative stress. J. Biol. Chem. 291, 7541–7557. 10.1074/jbc.m115.694810

Wang, S., Kong, W. and Zhao, Y. (2026). Microplastic-induced transcriptional stress in the filter-feeding ciliate *Stentor coeruleus*: a novel avenue for understanding unicellular responses. Eur. J. Protistol. 104, 126201. 10.1016/j.ejop.2026.126201

Wei, S., Wu, F., Liu, J., Ji, W., He, X., Liu, R., Yu, P. and Mao, L. (2023). Direct Quantification of Nanoplastics Neurotoxicity by Single-Vesicle Electrochemistry. Angew. Chem. Int. Ed. 62, e202315681. 10.1002/anie.202315681

Welch, B. L. (1947). The generalization of ‘Student’s’ problem when several different population variances are involved. Biometrika 34, 28–35. 10.1093/biomet/34.1-2.28

Williams, N. E. and Nelsen, E. M. (1997). HSP70 and HSP90 homologs are associated with tubulin in hetero-oligomeric complexes, cilia and the cortex of *Tetrahymena*. J. Cell Sci. 110, 1665–1672. 10.1242/jcs.110.14.1665

Williams, N. E., Tsao, C. C., Bowen, J., Hehman, G. L., Williams, R. J. and Frankel, J. (2006). The actin gene ACT1 is required for phagocytosis, motility, and cell separation of *Tetrahymena thermophila*. Eukaryot. Cell 5, 555–567. 10.1128/ec.5.3.555-567.2006

Yu, Z., Meng, L., Nguyen, C. H., Mamitsuka, H., Kanehisa, M. and Ogata, H. (2026). DeepKOALA: a scalable deep learning framework for KEGG Orthology assignment. Brief. Bioinform. 27, bbag445. 10.1093/bib/bbag445

Zhang, K. S., Blauch, L. R., Huang, W., Marshall, W. F. and Tang, S. K. Y. (2021a). Microfluidic guillotine reveals multiple timescales and mechanical modes of wound response in *Stentor coeruleus*. BMC Biol. 19, 63. 10.1186/s12915-021-00970-0

Zhang, L., Cervantes, M. D., Pan, S., Lindsley, J., Dabney, A. and Kapler, G. M. (2023). Transcriptome analysis of the binucleate ciliate *Tetrahymena thermophila* with asynchronous nuclear cell cycles. Mol. Biol. Cell 34, rs1. 10.1091/mbc.e22-08-0326

Zhang, Y., Wang, J., Geng, X. and Jiang, Y. (2021b). Does microplastic ingestion dramatically decrease the biomass of protozoa grazers? A case study on the marine ciliate *Uronema marinum*. Chemosphere 267, 129308. 10.1016/j.chemosphere.2020.129308

Zheng, W., Li, C., Zhou, Z., Chen, X., Lynch, M. and Yan, Y. (2025). Unveiling an ancient whole-genome duplication event in Stentor, the model unicellular eukaryotes. Sci. China Life Sci. 68, 825–835. 10.1007/s11427-024-2651-2

Zhong, L., Liu, Z., Yan, R., Johnson, S., Zhao, Y., Fang, X. and Cao, D. (2009). Aldo-keto reductase family 1 B10 protein detoxifies dietary and lipid-derived alpha, beta-unsaturated carbonyls at physiological levels. Biochem. Biophys. Res. Commun. 387, 245–250. 10.1016/j.bbrc.2009.06.123

Zhou, F., Wang, Y., Liu, X., Xu, S., Chen, D. and Wang, X. (2024). The effects of polystyrene microplastics on feeding, growth, and trophic upgrading of protozoan grazers. Sci. Total Environ. 952, 175986. 10.1016/j.scitotenv.2024.175986

